# Disentangling energetic, muscular, and neural contributions to slow reaching in a simulated musculoskeletal arm

**DOI:** 10.64898/2026.12.03.770889

**Authors:** Jhon P.F. Charaja, Isabell Wochner, Winfried Ilg, Georg Martius, Daniel F.B. Haeufle

## Abstract

Reaching movements slow down with aging and neurodegenerative motor disorders, yet musculoskeletal models controlled by policies optimized with minimum variance principle and reinforcement learning typically overshoot the moderate-to-slow movement speeds observed in these populations, and the mechanistic origins of this gap remain an open challenge. Here we used reinforcement learning control policies to control a musculoskeletal arm model with 40 muscle actuators and 13 degrees of freedom to isolate and test three candidate mechanisms of movement slowing in a controlled simulation framework. We introduced three independent modifications to a feedback control framework: (1) increasing the energetic cost in the reward function; (2) reducing muscle contractile properties (maximum isometric force, contraction velocity) and activation dynamics (activation and deactivation rate constants) to emulate age-related changes in muscle mechanics; and (3) constraining the maximum rate of change of muscle commands, producing a temporal effect on motor output similar to what is observed in bradykinesia. All three mechanisms reduced peak hand velocity from an unrealistically high baseline of *≈*232 cm/s to the *≈*100 cm/s observed in young adults, and at their strongest settings to *≈*60-80 cm/s, within the range reported for healthy older adults, while also reproducing the characteristic asymmetric bell-shaped velocity profiles observed in slow human movements. Mechanism 2 (age-related muscle changes) produced the largest velocity reductions, requiring, however, physiologically extreme parameter combinations to approach clinically observed slow velocities. Mechanisms 1 and 3 produced moderate reductions, with the effect of energetic cost depending on the choice of metabolic energy model. Generalization of the slowing effects to a multi-target drinking task demonstrated their applicability beyond simple point-to-point reaching in a reduced workspace. These results disentangle the contributions of energetics, muscle mechanics, and motor command dynamics to movement velocity, providing a principled basis for generating slow-movement references for assistive and rehabilitation applications.

**Author summary:** When we reach for an object, the brain and muscles work together to produce smooth, well-timed movements. In older adults and people with movement disorders such as Parkinson’s disease, these movements become noticeably slower. Several explanations have been proposed: the body may move slower to save energy, muscles may weaken and lose their ability to contract quickly with age, or the brain may send motor commands at a reduced rate. In real patients and older adults these factors are always intertwined, making it impossible to determine which matters most. To isolate each factor, we used a computer simulation of a human arm to systematically evaluated each proposed mechanism in isolation, something impossible to do in living subjects. All three mechanisms produced slower reaching movements. Age-related muscle weakening had the strongest effect, but only under unrealistically severe parameter reductions. Increased energetic cost and reduced motor command rate both produced moderate slowing, with results depending on how metabolic cost was calculated. Remarkably, the slowing effects transferred to a more natural movement, reaching to drink from a bottle, suggesting practical relevance for rehabilitation robotics and assistive devices that need to mimic slower, natural-paced arm movements.

## 1 Introduction

Reaching arm movements are essential for functional independence in activities of daily living, enabling individuals to interact with objects, perform self-care tasks, and manipulate their environment [1]. Neurological disorders, however, can impair upper-limb motor control, reducing movement accuracy, smoothness, and coordination [2, 3]. Wearable assistive devices have shown promise for compensating impaired upper-limb movement [4], and in these applications, predictive simulations of human-like kinematics can inform the design of assistive control policies by providing reference movements across a range of target positions and velocities.

Previous studies have used musculoskeletal arm models to predict point-to-point reaching movements by optimizing objective functions that combine endpoint variability, movement duration, and control effort [5–7]. Both optimal control and reinforcement learning have been used to optimize these objective functions, although the two approaches can yield different control strategies for the same objective function [8]. Yet all of the these studies reproduced key features of human motor behavior, including approximately straight hand trajectories and bell-shaped velocity profiles [9, 10]. However, the resulting movements typically exhibit peak velocities higher than those observed in healthy young adults [9–11].

Shadmehr et al. [12] proposed that, for a given reaching distance, there is an optimal movement duration and velocity that minimizes the total cost of the movement, balancing energy expenditure against the temporally discounted value of the reward. Several conditions can shift this optimum toward slower movements, increasing the energetic cost of movement slows it down. Shadmehr et al. [12] and Bruening et al. [13] added external mass to a reaching task and observed increased energy expenditure alongside decreased movement velocity. Similarly, Summerside et al. [14] showed that an inertia manipulation in young adults reproduces the slower movements typically observed in older adults, suggesting that slower movements are a rational consequence of higher energetic cost. Notably, these studies did not isolate the specific contribution of energetic cost alone, since added mass additionally alters limb inertia. This distinction matters because slower movements under added mass could reflect a deliberate strategy to minimize energetic expenditure, or simply the greater mechanical effort required to accelerate a heavier limb at the same speed, independent of any cost-based decision.

Beyond raising the energetic cost of movement, age-related changes in muscle mechanics also influence movement velocity [15]. Aging muscle is weaker, produces force less efficiently, and requires more time to reach maximal force [16, 17]. Consistent with this, older adults expend more metabolic energy and reach lower peak velocities than young adults [18–20], suggesting that movement slowness can also arise from weaker muscles with reduced contraction velocity and muscle activation rate. [15] demonstrated this relationship using a simplified model of a single joint actuated by two antagonistic muscles; whether reduced force-generating capacity, contraction velocity, and muscle activation rate have similar effects in a musculoskeletal arm model with redundant muscles acting across multiple joints remains untested.

Movement can also become slower through a distinct, neurally mediated mechanism, acting upstream of the muscle’s own activation dynamics. Bradykinesia, characterized by slowness of movement [21], has been associated with abnormal beta-band synchronization in cortico-basal-ganglia circuits, reduced muscle activation, and reduced rates of force development [22, 23], suggesting that movement slowness can also arise from reduced temporal modulation capability of motor commands and force production. In Parkinson’s disease, these neural changes co-occur with disease-related muscle weakness and other sensorimotor impairments, so the specific contribution of impaired motor command timing cannot be isolated from clinical observations alone.

The purpose of this study was to investigate whether the three mechanisms inferred from behavioral observations can, in isolation, account for the origin of movement slowness. Unlike behavioral or clinical observations, in which these mechanisms are naturally coupled and cannot be manipulated independently, we used a musculoskeletal arm model with 40 muscle actuators and 13 degrees of freedom, trained with a reinforcement learning framework, to isolate and systematically test each candidate mechanism in a controlled setting. We introduced three modifications to the classical predictive control framework, each testing one candidate mechanism: (i) we modified the objective function to *r* = *r*_task_ *− λ r*_energy_, where *λ r*_energy_ denotes the energetic cost, and increased the penalization weight *λ* to test whether a higher energetic cost of movement, without added mass, produces slower movements; (ii) we reduced the muscle maximum isometric force, maximum contraction velocity, and activation rate to test whether reduced force-generating capacity, contraction velocity, or activation rate slows movement; and (iii) we constrained the maximum rate of change of muscle commands, emulating bradykinesia, to test whether this reproduces the movement slowness observed in Parkinson’s disease. Identifying which mechanisms reliably modulate movement velocity provides a principled basis for generating reference trajectories at the moderate-to-slow speeds required for assistive and rehabilitation applications.

## 2 Methods

### 2.1 Musculoskeletal arm model

We used a musculoskeletal model of the human arm capable of performing three-dimensional reaching movements. The model comprises 13 degrees of freedom and 40 muscle actuators, enabling fully articulated shoulder, elbow, and wrist movements. The Hyfydy physics engine simulates the muscle actuator dynamics using elastic tendons and a Hill-type muscle model, which describes muscle force production as a function of muscle fiber length and contraction velocity [24]. Hyfydy uses variable step-size integration methods to solve the equations of motion [24], with the control frequency (*f*_ctrl_) defining the maximum integration step size, resulting in a fast inner loop solving the musculoskeletal dynamics and a slower outer loop updating the muscle commands. We used this biomechanical model to create reinforcement learning environments in which an agent learns how muscle activations influence movement dynamics.

### 2.2 Reaching task

The reaching task required the agent to move the hand to a target position and maintain it there for the remaining episode time, with behavior shaped by the reward function defined in Eq. 1. At the beginning of each episode, joint positions were randomized as **q** = **q**_home_ + *U* (*−*20*^◦^,* 20*^◦^*) and subsequently clipped to the anatomical range of motion [**q**_min_, **q**_max_]; the home configuration **q**_home_ places the arm vertically with the elbow flexed around 90*^◦^*. Similarly, initial joint velocities were drawn independently from **q̇** = *U* (*−*20*^◦^* s*^−^*^1^, 20*^◦^* s*^−^*^1^), while muscle commands and activations were set to zero. Target positions were sampled uniformly from a spherical workspace of radius 20 cm centered 25 cm in front, 2 cm lateral, and 18 cm inferior to the shoulder. Each episode lasted a fixed duration of 5 s, after which the environment was reset.

### 2.3 Control framework

Our control framework consists of a reinforcement learning policy, an execution noise model, and a musculoskeletal simulation (Fig 1). At each timestep *t* (every 10 ms; *f*_ctrl_ = 100 Hz), the policy receives an observation vector comprising muscle states (fiber length, fiber contraction velocity, force, and activation level) and task-related states (target position, hand position, and hand velocity), and outputs muscle commands *u_i,t_*, either predicted directly or as increments *u̇_i,t_ ∈* [*−*1, +1] accumulated through an integration stage, where *i* indexes individual muscle actuators. The muscle commands are then perturbed by signal-dependent noise with variance proportional to command amplitude, 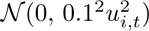 [25], yielding noisy commands *ũ_i,t_* that drive the musculoskeletal arm model. Within the musculoskeletal simulation, activation dynamics transform *ũ_i,t_* into muscle activation levels *a_i,t_*, which determine the resulting muscle force, given the current muscle length and velocity.

**Fig 1.**
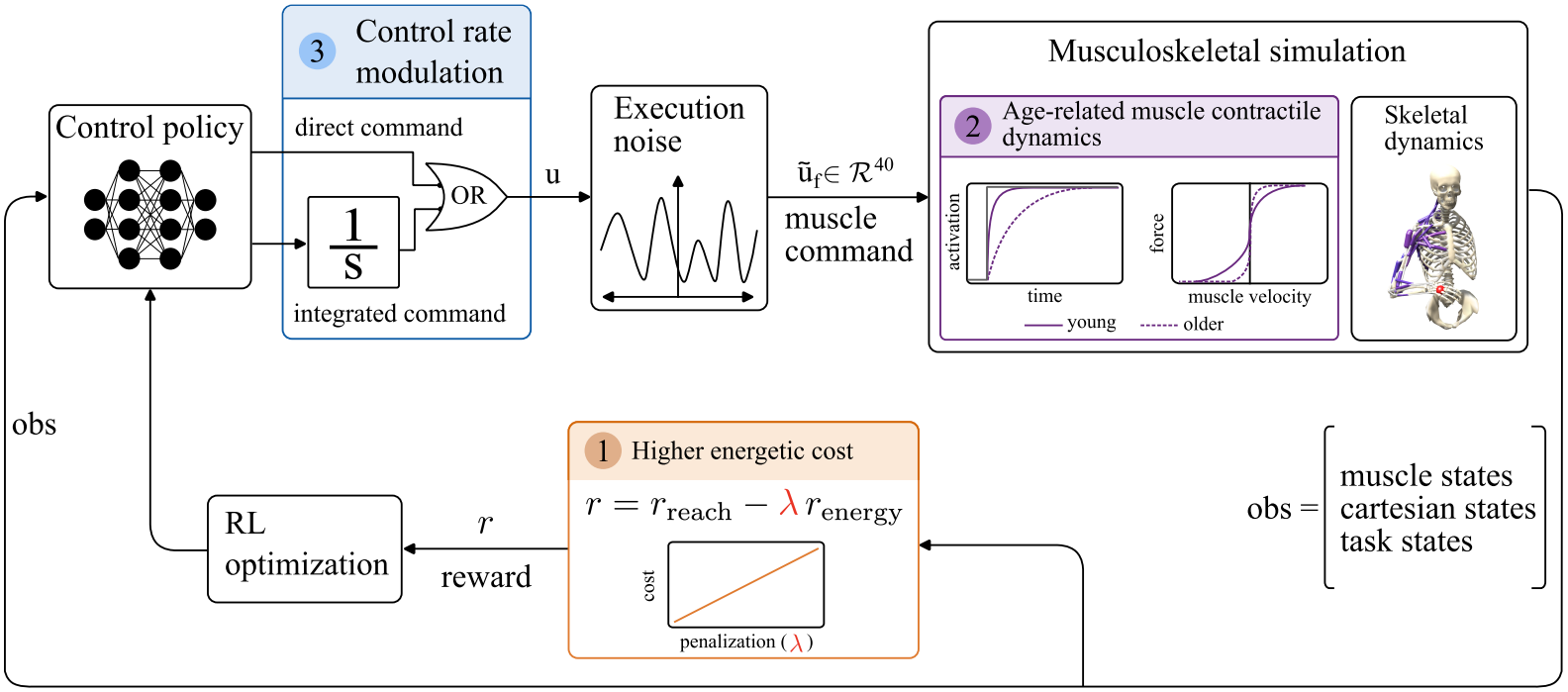
Control framework for reaching arm movements. At each timestep, the reinforcement learning policy receives an observation vector comprising muscle states, Cartesian hand states, and task states, and outputs muscle commands either directly or as increments accumulated through an integration stage (Mechanism 3). The commands are perturbed by execution noise before being applied to the musculoskeletal arm model, where aging-related changes in muscle contractile properties are tested (Mechanism 2). The model returns updated muscle states and hand kinematics to the policy, which optimizes a reward penalizing both task error and energy expenditure; increasing the energy penalty weight *λ* raises the energetic cost of movement (Mechanism 1).

Each candidate mechanism modifies one stage of this control pipeline (Fig 1): increasing *λ* raises the energetic cost of movement (Mechanism 1); independently reducing *f*_max_, *v*_max_, *c*_act_ or *c*_deact_ emulates aging-related changes in muscle mechanics (Mechanism 2); and constraining the maximum rate of command change captures the reduced temporal modulation of motor commands associated with bradykinesia (Mechanism 3).

#### 2.3.1 Control Policy

We parameterized the control policy using a multilayer perceptron with 256 neurons per hidden layer and ReLU activation functions. The policy was optimized using the Soft Actor-Critic (SAC) algorithm [26] ^1^, with learning rates of 10*^−^*^3^ for the critic *Q_ϕ_*, actor *π_θ_*, and entropy coefficient *α*. We used a discount factor of *γ* = 0.99 and a soft target-network update coefficient of *τ* = 0.005, such that *Q*_*ϕ*_target__ *← τ Q_ϕ_* + (1 *− τ*) *Q*_*ϕ*_target__. The replay buffer size was 5 *×* 10^5^ and the batch size was 256. Training used 10 parallel environments and began after collecting 3 *×* 10^5^ environment steps. During training, the agent alternated between collecting 1000 environment steps and performing 30 gradient update steps, during which the critic and actor parameters were optimized according to [26]:

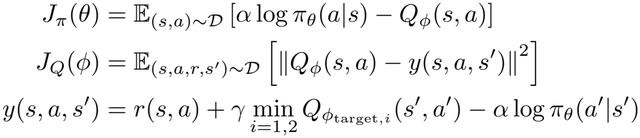

#### 2.3.2 Reward function

For all three evaluated mechanisms, the immediate reward for reaching movements was defined as

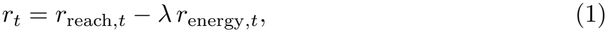

where *r*_reach*,t*_ encourages the hand to reach the target, *r*_energy*,t*_ penalizes muscle energy expenditure, and *λ* controls the strength of energy penalization.

The task reward was defined as

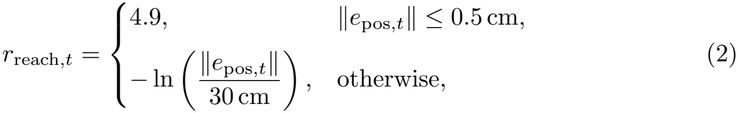

where *e*_pos_*_,t_* denotes the hand position error at time *t*. The reward was clipped at a position error of 0.5 cm, resulting in 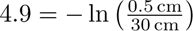; this clipping avoided jittery behavior near the target and introduced an implicit position tolerance at the reward level.

The energetic term was defined as the mean muscle energy rate across all muscles,

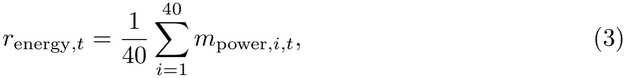

where *m*_power*,i,t*_ is the energy rate expenditure of muscle *i* at time *t*, approximated using one of the five metabolic energy models described in Section 2.4.1.

### 2.4 Mechanisms to modulate movement velocity

As motivated in the introduction, we developed a framework that integrates three mechanisms to slow reaching movements without directly prescribing a target movement duration or peak velocity; in each case, slower movements emerge indirectly as a consequence of the formulation (Fig 1). Mechanism 1 increases the penalization of muscle energy expenditure in the reward function. Mechanism 2 scales down muscle contractile properties (*f*_max_ and *v*_max_) and activation dynamics (*c*_act_ and *c*_deact_) to emulate aging-related changes in muscle mechanics. Mechanism 3 constrains the rate of change of muscle commands. To characterize the effect of energetic cost on movement velocity, we systematically varied the penalization coefficient *λ* from 3 to 2187 under Mechanism 1. For Mechanisms 2 and 3, *λ* was held fixed at 27, a value selected based on the results of Mechanism 1 (Section 3.1).

#### 2.4.1 Mechanism 1: Higher energetic cost

To test whether a higher energetic cost of movement produces slower reaching, we increased the penalty coefficient *λ* while holding the task reward *r*_reach_*_,t_* fixed (Eq. 1), which scales the energetic cost the agent faces during each movement. Because the effect of this penalization may depend on how metabolic cost is quantified, we tested five energetic models of increasing complexity.

##### Metabolic energy models

Metabolic energy expenditure can be formulated at varying levels of physiological detail. At the simplest level, we considered three standard approximations used in biomechanical studies, which scale energy expenditure with the sum of squared muscle activation alone SMA, or weighted by physiological cross-sectional area SMA-PCSA or muscle mass SMA-Mass [27]. Physiological cross-sectional area and muscle mass were obtained from the Hyfydy physics engine, which computes these values using a specific tension of 25 N/cm^2^ and a muscle density of 1059.7 kg/m^3^ [28, Section Muscle].

At an intermediate level of detail, `MER-Wong` [29] estimates metabolic energy rate as 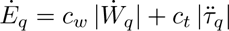, where *Ẇ_q_* is the mechanical power of joint *q*, *τ_q_* is its torque, *c_w_* = 4.2 is the metabolic cost per unit of mechanical work, and *c_t_* = 8.5 *×* 10*^−^*^2^ is a weighting coefficient; both values were taken from the original study [29].

At the highest level of detail, MER-Uchida [30, 31] computes the metabolic energy rate as

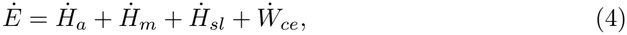

where *Ḣ_a_* is the activation heat rate, *Ḣ_m_* is the maintenance heat rate, *Ḣ_sl_* is the shortening and lengthening heat rate, and *Ẇ_ce_* is the mechanical work rate of the contractile element. Heat rates are computed from the muscle fiber fast/slow-twitch ratio, muscle mass, activation level, and fiber length, velocity and force. We used *v*_max_ = 10 fiber lengths/s to maintain consistency with the muscle contractile properties defined in the Hyfydy user manual [24]. We assumed a fast/slow-twitch ratio of 0.5 for all muscles, representing a generic mixed-fiber composition in the absence of muscle-specific fiber-type data.

##### Normalization of energy rates

The five energetic models are not expressed in consistent physical units. `SMA` is dimensionless, bounded between 0 and 1; `SMA-PCSA` has units of area (m^2^); `SMA-Mass` has units of mass (kg); and `MER-Wong` and MER-Uchida are true metabolic power estimates, in watts (W). To make the penalization coefficient *λ* comparable across models, we divided each model’s output by a model-specific normalization constant yielding a dimensionless energy cost between 0 and 1: For `SMA-PCSA` and `SMA-Mass` we used to the maximum physiological cross-sectional area and maximum muscle mass across all muscles, respectively. For `MER-Wong` and MER-Uchida, there is no general or intuitive maximum value, since the energy rate depends nonlinearly on activation, muscle force, and fiber velocity. We therefore estimated it empirically: using a policy trained under the `SMA` model, we generated 100 random reaching movements per penalty coefficient *λ*, recorded the energy rate under each formulation, and identified the peak value per movement. The normalization constants were taken as the highest average value: *≈*200 W for `MER-Wong` and *≈*170 W for MER-Uchida, additional details in Appendix A.1.

#### 2.4.2 Mechanism 2: Age-related modifications of muscle contractile and activation properties

As motivated in the introduction, mechanical properties of skeletal muscles change with aging [17, 32, 33]. To explore whether aging-related changes in muscle mechanical properties produce slower reaching movements, we independently scaled down the maximum isometric force *f*_max_*_,i_*, maximum contraction velocity *v*_max_*_,i_*, and the activation *c*_act_ and deactivation *c*_deact_ rate constants of each muscle in our musculoskeletal arm model.

Muscle activation dynamics in Hyfydy are governed by [24]

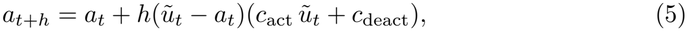

where *ũ_t_* is the noisy muscle command, *a_t_* is the resulting muscle activation, and *c*_act_ and *c*_deact_ are the activation and deactivation rate constants (s*^−^*^1^), respectively.

Reducing the activation rate constant *c*_act_ increases the time required to reach maximum activation, whereas reducing the deactivation rate constant *c*_deact_ increases the time required to cease activation once the excitation signal is removed (Fig 2). The resulting activation *a_t_* subsequently determines the contractile force produced by the muscle actuator.

**Fig 2.**
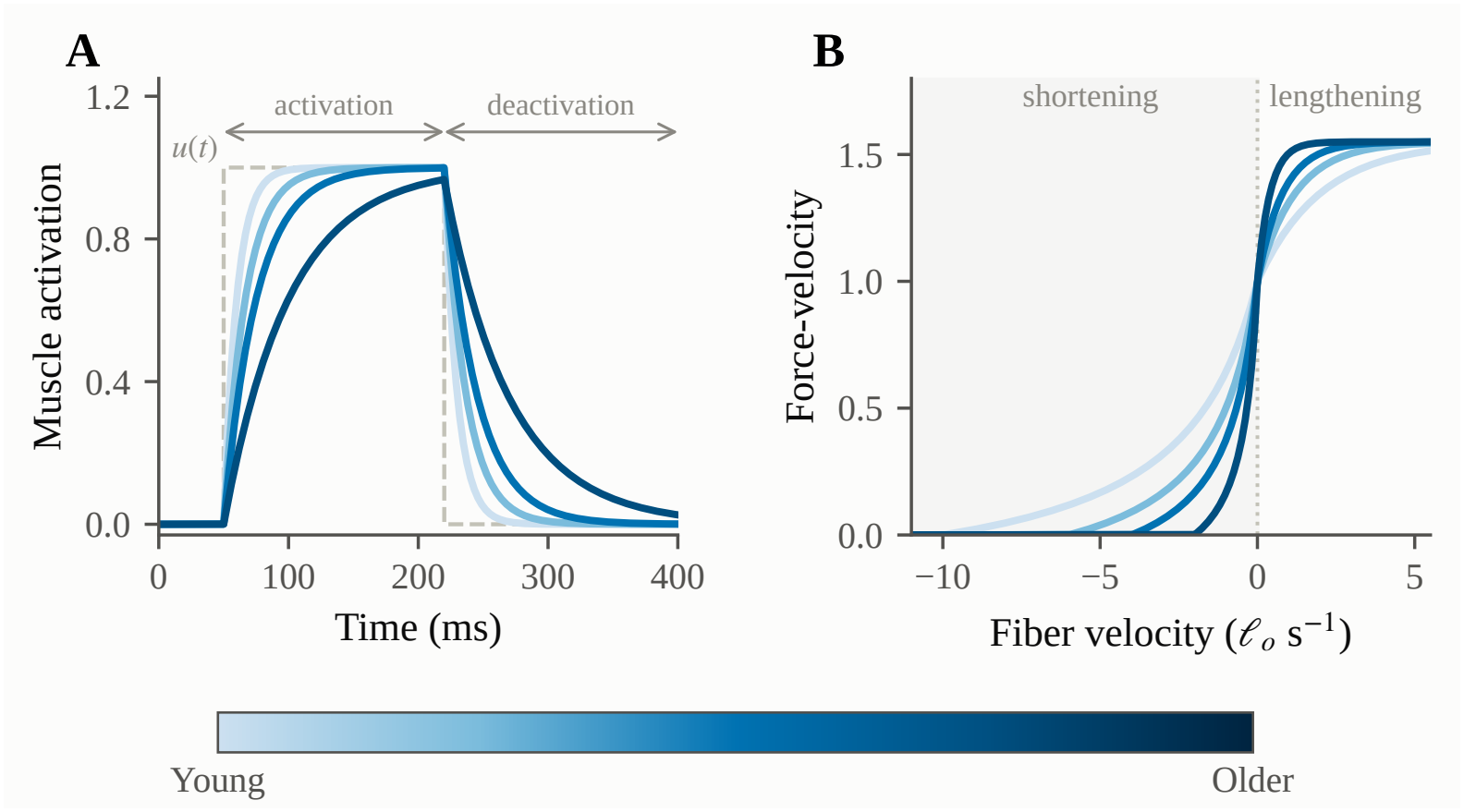
Aging-related changes in muscle contractile properties. Color bar indicates the aging level, from young (light) to older (dark). (A) Muscle activation dynamics in response to a step neural command *u*(*t*) (dashed line). Reducing the activation and deactivation rate constants *c*_act_ and *c*_deact_ slows both the rise of activation toward the command and its decay after the command is removed. (B) Normalized force–velocity relationship. Reducing the maximum contraction velocity *v*_max_ (in optimal fiber lengths per second, *ℓ_o_* s*^−^*^1^) compresses the shortening side of the curve, so force falls to zero at progressively lower shortening velocities.

The muscle actuator produces a contractile force that depends nonlinearly on activation level, muscle length, and muscle velocity. This force is transmitted through the tendon to the joint, where the resulting torque drives arm motion. Hyfydy uses a modified implementation of the equilibrium muscle model of [34] to compute muscle contraction force, with additional details available in the Hyfydy user manual [24, Section 3.3]. Omitting the pennation angle, this force is proportional to

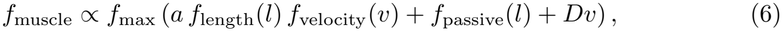

where *a* is muscle activation, *l* and *v* are the normalized fiber length and velocity, *f*_length_(*l*) and *f*_velocity_(*v*) are the active force-length and force-velocity multipliers, *f*_passive_(*l*) is the passive force-length multiplier, and *D* is a damping coefficient; further details on these functions are available in Hyfydy user manual [24].

We modified two parameters in this equation: the maximum isometric force *f*_max_, and the maximum contraction velocity *v*_max_, which normalizes fiber velocity before it enters *f*_velocity_(*v*). Reducing *f*_max_ scales the whole equation down uniformly, lowering the maximum force the muscle can produce without changing the shape of *f*_length_(*l*) or *f*_velocity_(*v*). Reducing *v*_max_ instead compresses the force-velocity curve, so the muscle loses force capacity at a lower shortening velocity (Fig 2).

#### 2.4.3 Mechanism 3: Reduced muscle command rate

To further regulate movement velocity, we introduced a control-rate scaling parameter, *β*, in the muscle-command integration stage:

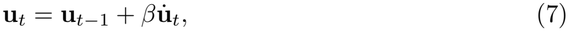

where **u̇** *_t_ ∈* [*−*1, +1] is the command increment predicted by the control policy and **u***_t_* is the resulting muscle excitation. The parameter *β ∈* (0, 1] controls the rate at which muscle commands can change, where smaller values constrain rapid changes in muscle activation.

### 2.5 Evaluation setup

We trained a separate control policy for each parameter value of each mechanism, varying one parameter at a time: the penalty coefficient *λ* for Mechanism 1; *f*_max_, *v*_max_, *c*_act_, and *c*_deact_ for Mechanism 2; and *β* for Mechanism 3. Each configuration was trained with five independent random seeds to account for the stochasticity of both the RL optimization and the training environment, in which target positions and initial joint configurations were randomized. For each trained policy, we recorded 100 reaching movements and averaged the resulting kinematics to analyze the effect of the varied parameter.

#### 2.5.1 Horizontal reaching task

Although the policies were trained to reach throughout a three-dimensional workspace, they were evaluated in a horizontal plane containing two targets (Fig 3A; black spheres). Both targets were located 25 cm anterior and 18 cm inferior to the shoulder, offset 10 cm to the left and right, respectively, yielding a movement amplitude of 20 cm. The policies reached back and forth between the two targets with unconstrained shoulder, elbow, and wrist motion, although wrist displacement remained minimal. The resulting arm posture was close to vertical, with the elbow flexed at approximately 90*^◦^* (Fig 3B), closely matching the planar reaching setup of Gordon et al. [11].

**Fig 3.**
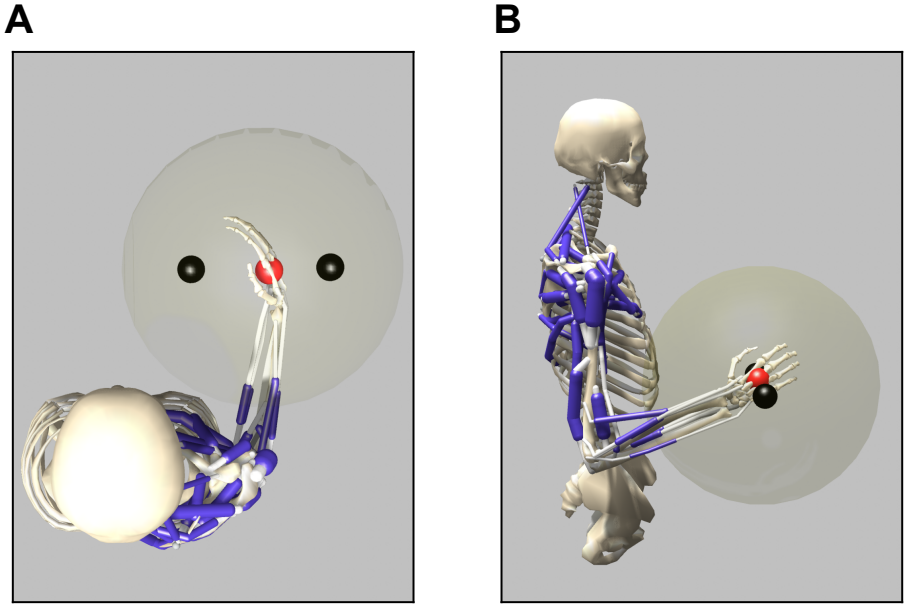
Horizontal reaching task with two target positions. The arm alternated between two target positions (black spheres) placed 20 cm apart within the reachable workspace (translucent grey sphere), shown from a top view (**A**) and a side view (**B**). A movement was deemed successful when hand position was within 3 cm of the target and hand velocity fell below 5 cm/s, upon which the target switched to the opposite side.

We used the data of Gordon et al. [11] to define a reference speed for normal human reaching. In their fast movement condition, mean movement times ranged from 225 ms at an amplitude of 2.4 cm to 483 ms at 33.6 cm. Linear interpolation to their 19.2 cm amplitude, comparable to the 20 cm evaluated here, gives a movement time of 364 ms, which corresponds to a peak velocity of approximately 100 cm/s under the minimum-jerk relation *v*_peak_ = 1.875 *D/T* [10]. We adopted this value as the reference for normal movement speed and considered peak velocities below it to indicate slowed movement.

A reaching movement was considered successful when the hand was within 3 cm of the target and its velocity fell below 5 cm/s, at which point the target switched to the opposite position. Movement onset *t*_onset_ was defined as the timestep immediately after a new target was sampled, and movement offset *t*_offset_ as the first timestep satisfying the success criterion for that target. Total energy expenditure over each movement was computed as 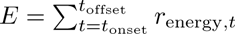 and the corresponding energetic cost as *λ E*.

#### 2.5.2 Drinking task

To test whether the three mechanisms also slow movements beyond the point-to-point reaching task of Section 2.5, we designed a drinking task involving a larger workspace and multiple sequential targets. Starting from a resting position (A), the hand moved to the bottle (B), then to the mouth (C) (Fig 4), so the movement was defined by the target sequence A–B–C. The control framework was otherwise unchanged: the reward function, observation vector, success criterion, and number of random seeds were identical to those used in the point-to-point reaching setup, and the only addition was a new workspace near the face from which target positions were sampled during training. Hand muscles were not actuated by the policies, and the bottle was attached to the hand solely for visualization. For each mechanism, we trained new policies using the parameter values that produced the fastest and slowest reaching movements (Section 3, Appendix D), and compared their kinematics to assess whether the slowing effects generalize to more complex, multi-target movements.

**Fig 4.**
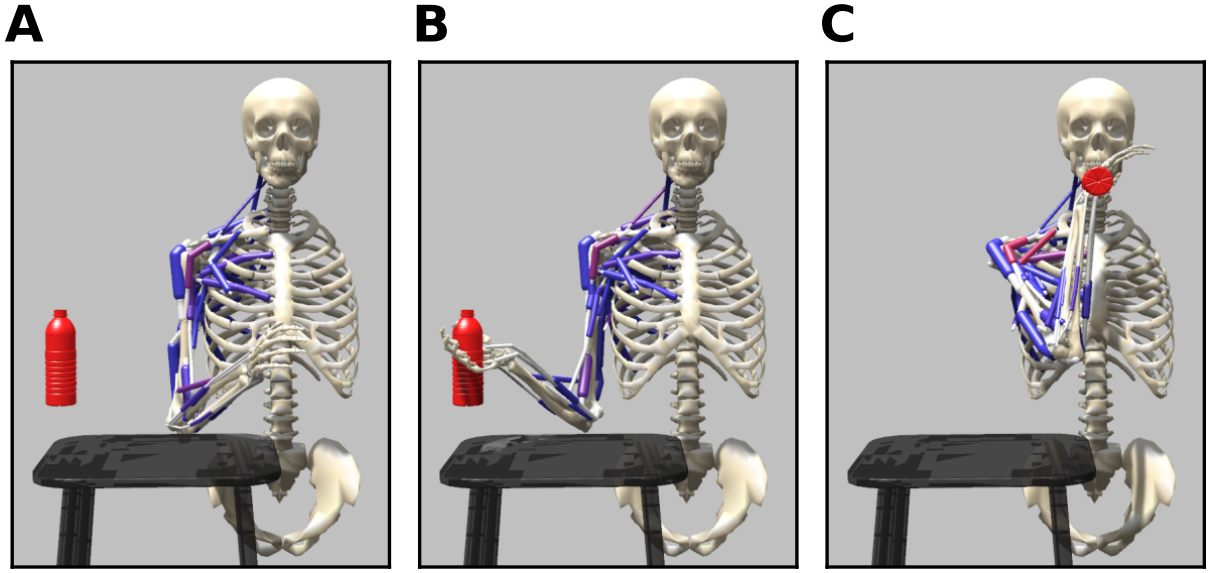
Drinking task environment. Snapshots of the musculoskeletal arm model at the three key postures of the drinking movement. Starting from a resting position (A), the hand reaches for the bottle (B), brings it to the mouth (C), and then returns it to its initial position. The hand muscles were not actuated by the control policy, and the bottle and table are shown for visualization only.

## 3 Results

All three mechanisms reduced peak velocity relative to the reference value of *≈*232 cm/s obtained with the original model parameters at the lowest energetic penalization (Fig 5, Fig 7, and Table 1), though the magnitude of reduction differed substantially across mechanisms. Mechanism 2 (age-related modifications of muscle contractile and activation properties) produced the greatest reductions, with peak velocities as low as *≈*62 cm/s when all muscle properties were simultaneously reduced to their minimum values (20 % level; Table 1). Mechanism 1 (higher energetic cost) yielded comparably strong reductions, with peak velocities reaching *≈*66 cm/s at the highest penalization level (*λ* = 729) for `MER-Wong` (Fig 5). Mechanism 3 (reduced muscle command rate) produced more moderate reductions, with peak velocities converging to approximately 80–100 cm/s across all energetic models at the lowest control rate (*β* = 0.01; Fig 7).

**Fig 5.**
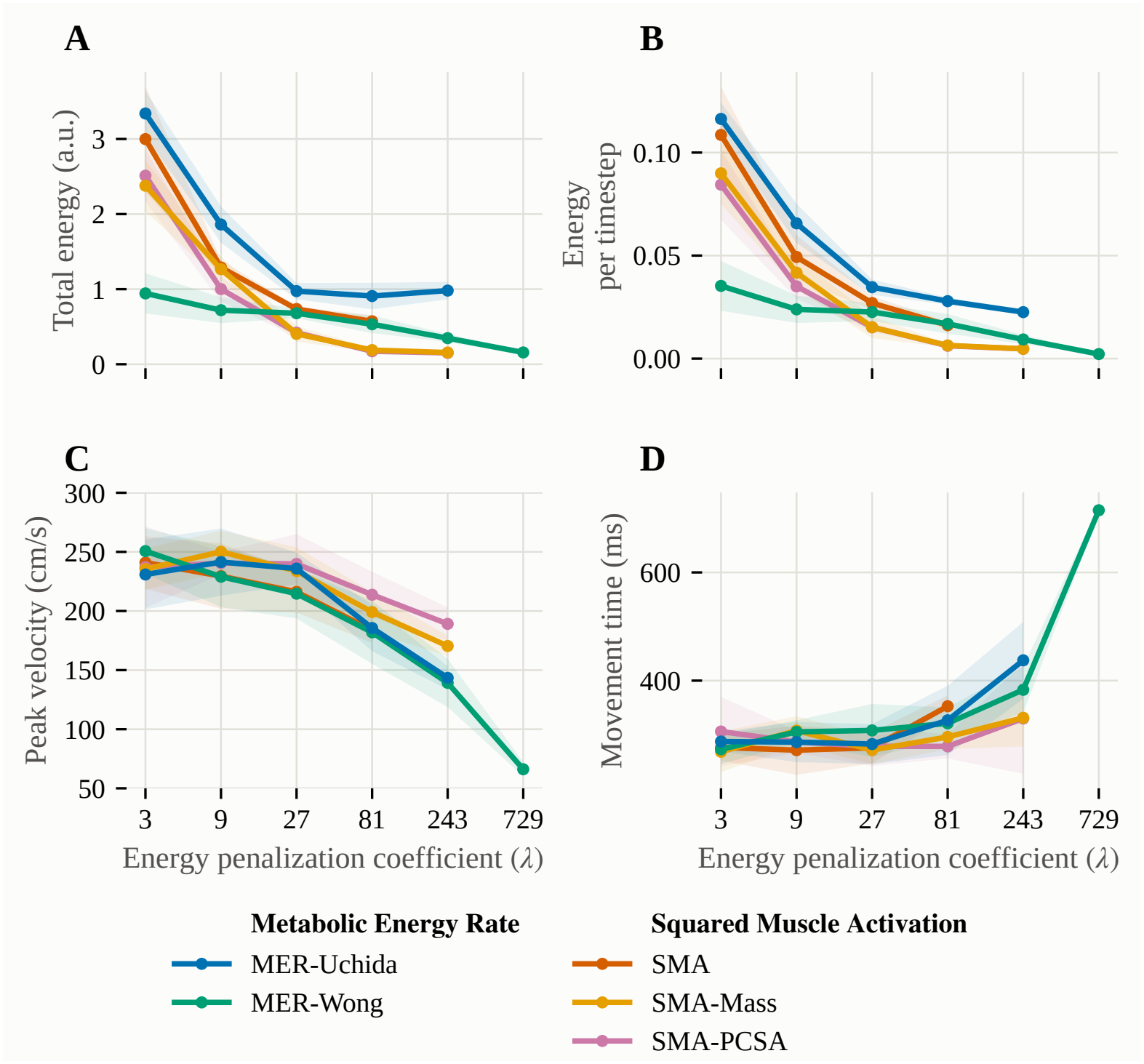
Effect of the energy penalization coefficient *λ* on (**A**) total energy, (**B**) energy per timestep, (**C**) peak velocity, and (**D**) movement time for left-to-right movement direction. Lines represent the mean across five independently trained agents, shaded bands indicate *±*1 standard deviation. `SMA-Mass`, `SMA-PCSA` and MER-Uchida converged only for *λ ≤* 243 and `SMA` only for *λ ≤* 81, as training failed at higher *λ* for these models.

**Fig 6.**
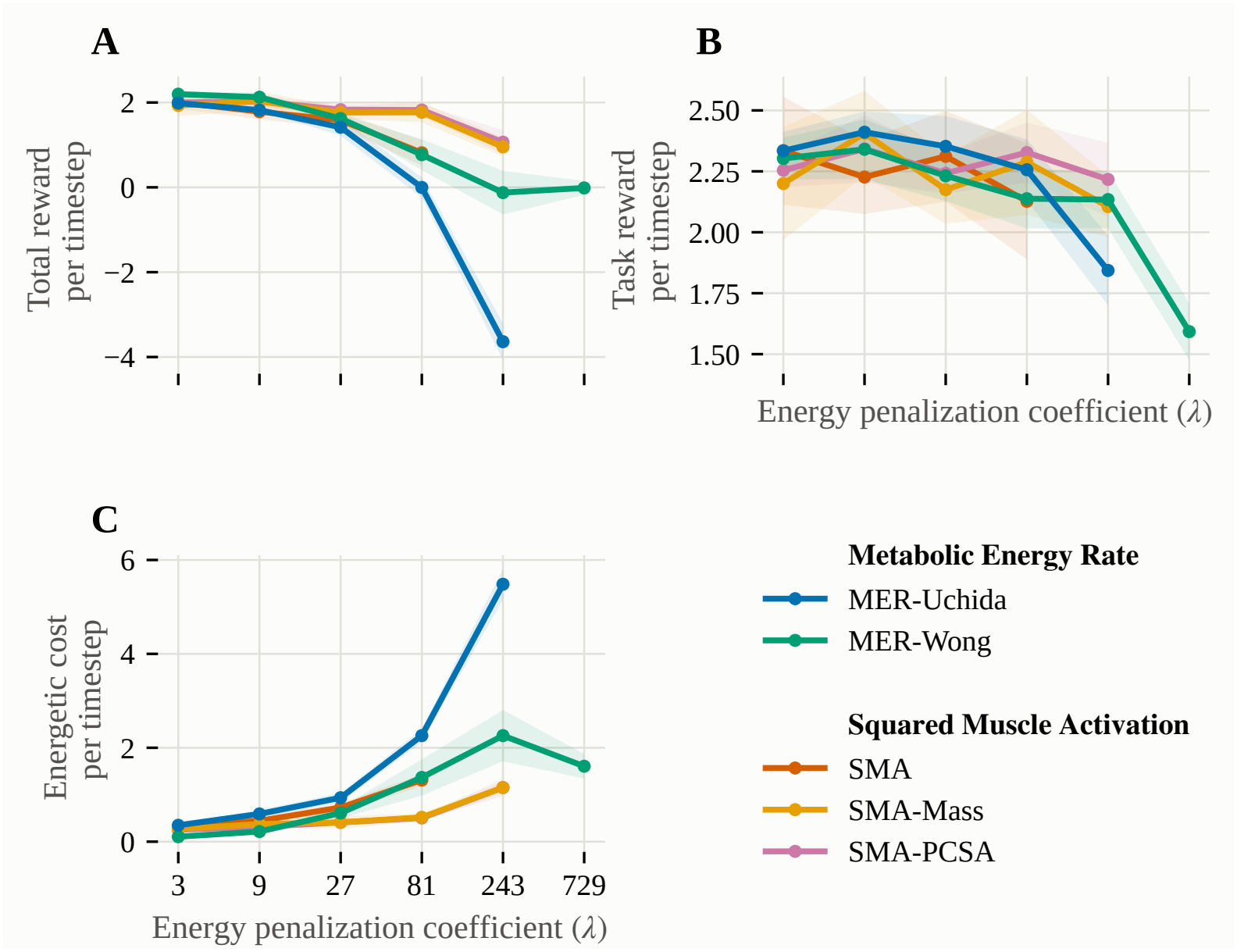
Reward decomposition across energy penalization coefficients (*λ*) for five energetic models and left-to-right movement direction. The energetic cost quantifies energy expenditure weighted by *λ*. Lines represent the mean across five independently trained agents, shaded bands indicate *±*1 standard deviation. `SMA-Mass`, `SMA-PCSA`, and MER-Uchida are shown only for *λ ≤* 243, and `SMA` only for *λ ≤* 81, as training failed at higher penalization levels for these models. All rewards are expressed as means per timestep.

**Fig 7.**
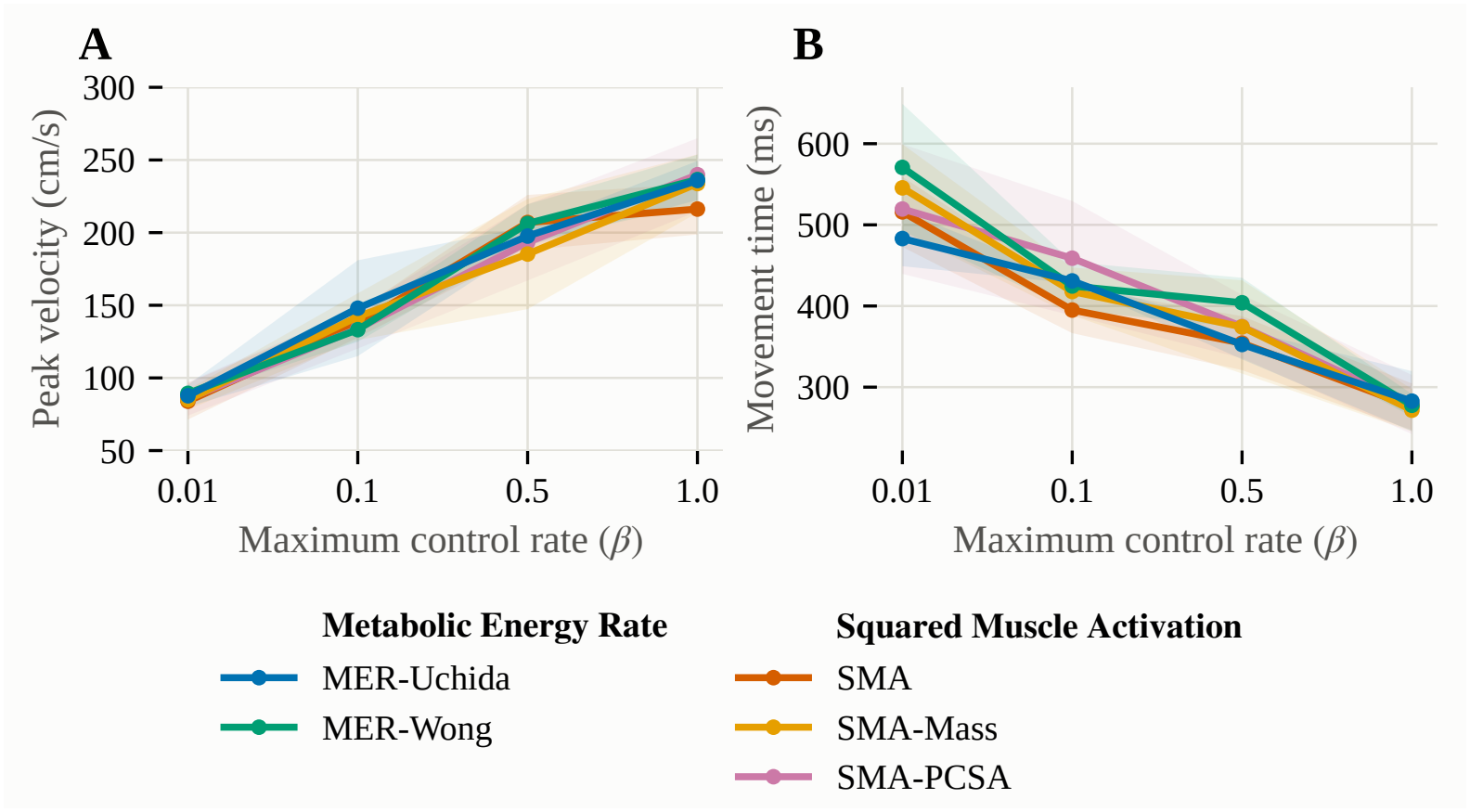
Effect of the maximum control rate (*β*) on (**A**) peak velocity and (**B**) movement time for five energetic models and left-to-right movement direction. Lines represent the mean across five independently trained agents, shaded bands indicate *±*1 standard deviation.

**Table 1.** Peak velocity and movement time for MER-Uchida (left-to-right direction, *λ* = 27) under isolated and simultaneous reduction of all muscle mechanical properties. The 100% level corresponds to the original model parameters. Entries marked with – indicate optimization failures. For each parameter level, the largest **decrease** and **increase** relative to each reduction level are highlighted in **blue** and **orange**.

|  | **Peak Velocity (cm/s)** |  |  |  |  | **Movement Time (ms)** |  |  |  |  |
| **Level (%)** | *c*<sub>act</sub> | *c*<sub>deact</sub> | *v*<sub>max</sub> | *f*<sub>max</sub> | **All** | *c*<sub>act</sub> | *c*<sub>deact</sub> | *v*<sub>max</sub> | *f*<sub>max</sub> | **All** |
|---|---|---|---|---|---|---|---|---|---|---|
| 100 | 232 | 232 | 232 | 232 | 232 | 266 | 266 | 266 | 266 | 266 |
| 80 | **188** | 194 | 193 | 201 | **170** | **313** | 209 | 300 | 301 | **330** |
| 60 | 228 | 203 | **182** | 189 | **153** | 263 | 279 | 270 | **301** | **332** |
| 40 | 217 | 183 | **152** | 162 | **124** | 349 | 323 | 311 | **432** | **434** |
| 20 | 181 | 163 | 130 | **125** | **62** | 305 | 320 | 382 | **429** | **696** |
| 5 | 159 | **152** | – | – | – | **328** | 281 | – | – | – |

Although the results below are presented for left-to-right movement direction; the same qualitative behaviour was observed for right-to-left movements (Appendix A.3, B.1, and C.2).

The proposed mechanisms also produced slower movements in the drinking task (Fig 8). The original model parameters together with *λ* = 27 and *β* = 1.0 produced the fastest movement, with peak velocities of *≈*214 cm/s in the first movement and *≈*291 cm/s in the second (Table 3). The slowest movement was obtained by reducing the muscle properties to 40 % of their original values while keeping the same *λ* and *β*, which lowered the peak velocities to *≈*101 cm/s and *≈*108 cm/s, respectively (Fig 8). Other combinations of reduced muscle properties and control rate either did not lower peak velocity further or did so only at the cost of a substantial reduction in endpoint accuracy (Appendix D).

**Fig 8.**
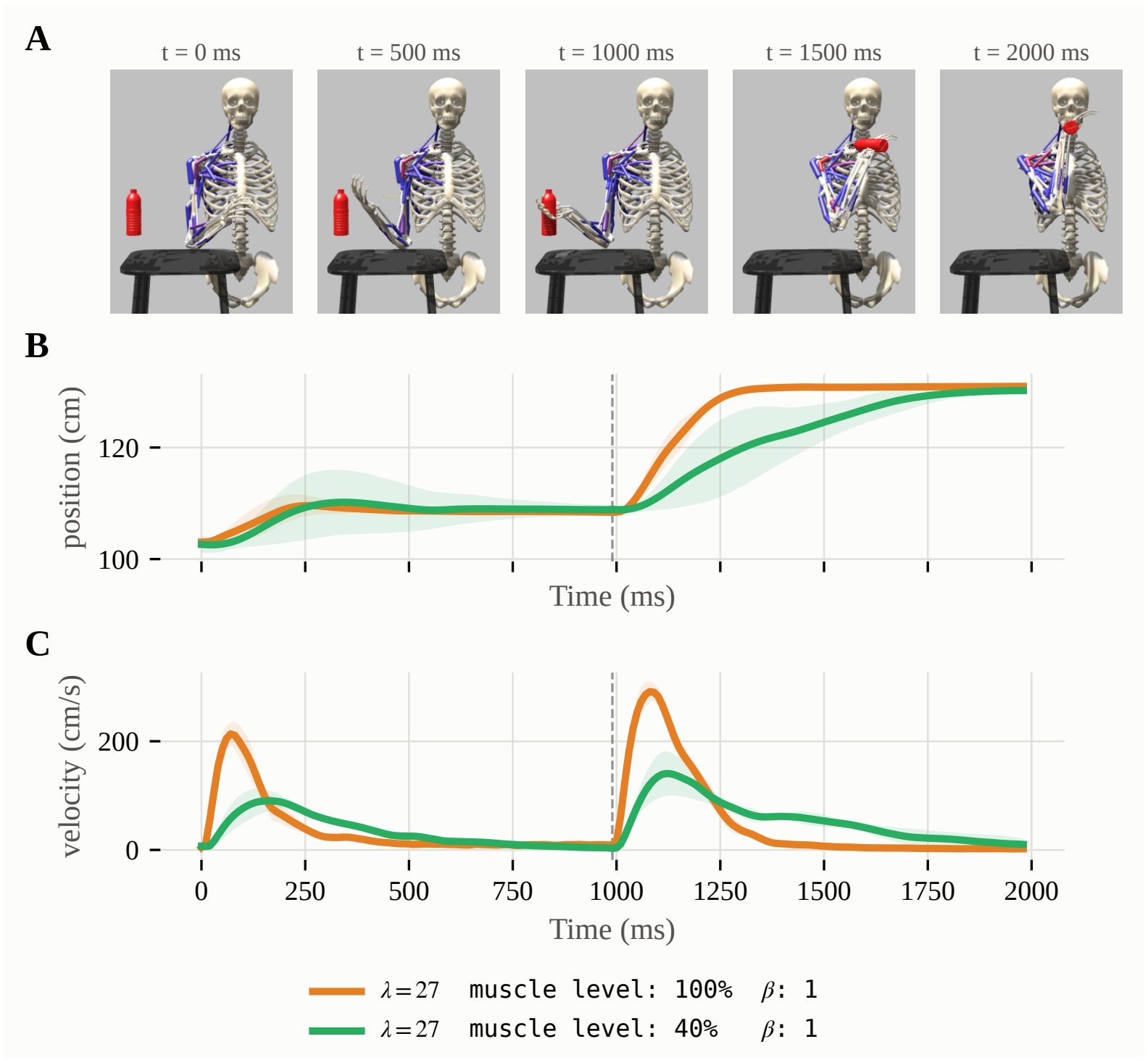
Demonstration of movement slowing mechanisms on a drinking task. Reducing the muscle strength level systematically slows movement while preserving task completion across a two-phase sequential task: the hand first moves from rest to grasp a bottle on a table, then transports it to the mouth (Section 2.5.2). The dashed vertical line marks the onset of the second sub-movement (*≈*1000 ms). All policies share the same training parameters (*λ* = 27, *β* = 1); movement speed is modulated solely by scaling the muscle strength level from 100% (original values, orange) to 40% (most reduced, green). **(A)** Representative skeletal postures at selected time points (*t* = 0–2000 ms). **(B)** Hand position profile. **(C)** Hand velocity profile.

**Fig 9.**
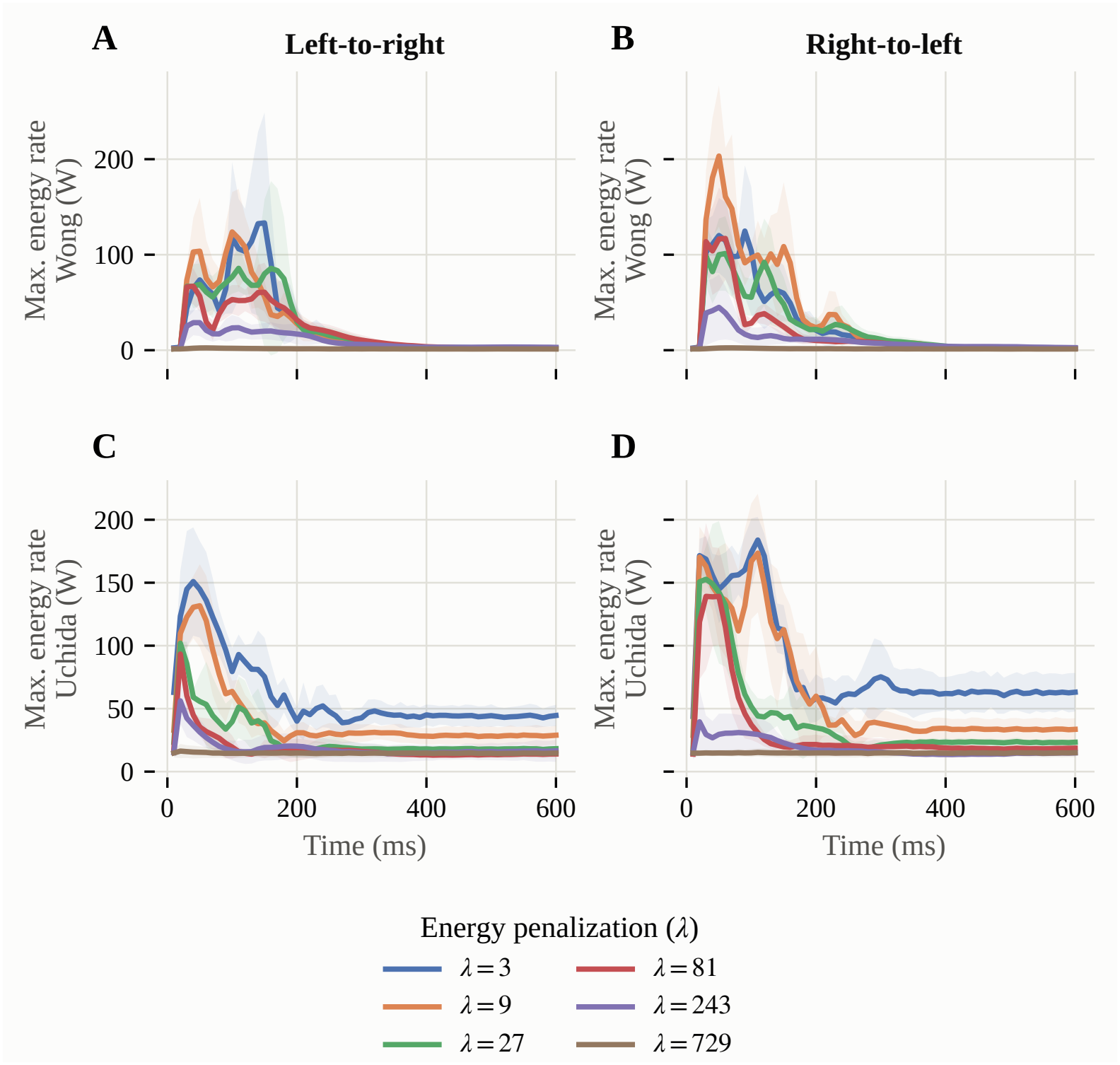
Maximum energy rate predicted by `MER-Wong` (**A**, **B**) and MER-Uchida (**C**, **D**) for two movement directions and across energy penalization levels (*λ*). In both cases the maximum value across joints or muscles was retained at each time step. Shaded areas represent the standard deviation across 100 trials. Peak values (`MER-Wong`: *∼*200 W at *λ* = 9; MER-Uchida: *∼*170 W at *λ* = 3) were used as normalization constants.

### 3.1 Higher energetic cost

Increasing the energy penalization coefficient *λ* monotonically reduced total energy expenditure across all energetic models (Fig 5A). This is consistent with an expected optimization of the reward function Eq. 1 and indicating robust convergence across independently trained agents. Not all models produced viable policies across the full *λ* range: `SMA` succeeded only up to *λ* = 81; `SMA-PCSA`, `SMA-Mass`, and MER-Uchida up to *λ* = 243; and only `MER-Wong` yielded successful reaching movements at *λ* = 729.

`SMA-Mass` and `SMA-PCSA` achieved the largest overall energy reductions, converging to nearly identical values. MER-Uchida showed saturation in energy reduction for *λ ≥* 27, whereas `MER-Wong` did not exhibited a plateau for the evaluated *λ* range. Nevertheless, energy-per-timestep continued to decline even as total energy expenditure stabilized (Fig 5B), consistent with a progressive increase in episode duration.

Peak velocity decreased with increasing *λ* across all energetic models and the left-to-right movement direction (Fig 5C). Penalization values of *λ ≤* 27 produced comparable peak velocities across all models, whereas *λ ≥* 81 progressively reduced peak velocity. All energetic models produced comparable peak velocities of *≈*266 cm/s at *λ* = 3. At their respective highest *λ*, `MER-Wong` produced the most pronounced reduction (*≈*66 cm/s; *λ* = 729), followed by MER-Uchida (*≈*140 cm/s; *λ* = 243) and the `SMA` models (*≈*180 cm/s on average; *λ* = 243).

Movement duration followed a similar increasing trend to peak velocity across the low (*λ ≤* 27) and high (*λ ≥* 81) energy penalization ranges (Fig 5D). All energetic models produced comparable movement durations of *≈*300 ms at *λ* = 3. At their respective highest *λ*, `MER-Wong` showed the largest increase (*≈*714 ms; *λ* = 729), followed by MER-Uchida (*≈*440 ms; *λ* = 243), while the `SMA` models converged to similar values (*≈*330 ms on average; *λ* = 243).

The total reward per timestep decreased with increasing *λ* across all energetic models (Fig 6A). At the lowest penalization value (*λ* = 3), all models obtained comparable reward values of *≈*2 per timestep. MER-Uchida showed the strongest reductions, reaching negative values of approximately *−*3.6 at *λ* = 243. In contrast, the `SMA` models maintained positive values of *≈*1 throughout the full *λ* range, with `SMA-Mass` and `SMA-PCSA` showing nearly identical trajectories. `MER-Wong` showed a plateau around 0 for *λ* = 243 to *λ* = 729.

The energetic cost per timestep increased with increasing *λ* across all energetic models (Fig 6C), despite a corresponding reduction in energy consumption per timestep, as the growth in *λ* outpaced the reduction in energy per timestep (Fig 5B). At the lowest penalization value (*λ* = 3), all models produced comparable energetic costs of *≈*0.25 per timestep. MER-Uchida showed the strongest increases, reaching values of *≈*5.5 at *λ* = 243. In contrast, the `SMA` models showed only modest increases, converging to *≈*1.2 cost per timestep. `MER-Wong` showed a monotonic increment for *λ ≤* 243, converging to *≈*1.6 cost per timestep.

Increasing *λ* gradually reduced the task reward per timestep for `MER-Wong` and MER-Uchida, while the `SMA` models showed inconsistent behavior across the full *λ* range (Fig 6B). At their respective highest *λ*, `MER-Wong` and MER-Uchida achieved similar task rewards of *≈*1.6 and *≈*1.85 per timestep, respectively, while the `SMA` models converged to *≈*2.2 per timestep.

### 3.2 Mechanism 2: Age-related modifications of muscle contractile and activation properties

Reducing any single muscle property, whether contractile (*v*_max_ or *F*_max_) or activation (*c*_act_ or *c*_deact_), to its minimum value produced only moderate effects on peak velocity and movement duration (see Table 1). The reference condition (100%) used the original model parameters (*c*_act_ = 100 Hz, *c*_deact_ = 25 Hz, *f*_max_ = 100%, and *v*_max_ = 10 *l*_0_ s*^−^*^1^), yielding a peak velocity of *≈*232 cm/s and a movement duration of *≈*266 ms. Reducing the activation dynamics parameters in isolation kept peak velocity above *≈*160 cm/s and movement duration below *≈*330 ms. Similarly, reducing the contractile parameters in isolation kept peak velocity above *≈*130 cm/s and movement duration below *≈*430 ms. When all four parameters were simultaneously reduced to their minimum values, peak velocity dropped to *≈*62 cm/s and movement duration extended to *≈*696 ms. Although these results are presented for MER-Uchida and the left-to-right movement direction (Table 1), the same qualitative behaviour was observed across all remaining energetic models and movement directions (Appendix B.1).

Simultaneously increasing the energy penalization coefficient (*λ*) compounded the reduction in peak velocity and prolonged movement duration (Table 2). For instance, at the 60% muscle property level, increasing *λ* reduced peak velocity from *≈*153 cm/s to *≈*68 cm/s and prolonged movement duration from *≈*332 ms to *≈*773 ms. Moreover, higher penalization levels reduced the range of muscle property levels for which the optimizer could find control policies satisfying the kinematic criteria defined in Section 2.5; at *λ* = 243, the position tolerance had to be relaxed from 3 cm to 5 cm to obtain any successful reaching movements.

**Table 2.** Peak velocity and movement time for MER-Uchida (left-to-right direction) under simultaneous reduction of all muscle mechanical properties at different energy penalization levels (*λ*). The 100% level corresponds to the original model parameters. Entries marked with – indicate optimization failures. Values obtained under a relaxed position tolerance of 5 cm are highlighted in **red**.

|  | **Peak Velocity (cm/s)** |  |  | **Movement Time (ms)** |  |  |
| **Level (%)** | *λ* = 27 | *λ* = 81 | *λ* = 243 | *λ* = 27 | *λ* = 81 | *λ* = 243 |
|---|---|---|---|---|---|---|
| 100 | 232 | 186 | 143 | 266 | 327 | 438 |
| 80 | 170 | 149 | **83** | 330 | 393 | **481** |
| 60 | 153 | 119 | **68** | 332 | 476 | **773** |
| 40 | 120 | 81 | – | 434 | 667 | – |
| 20 | 62 | – | – | 696 | – | – |
| 5 | – | – | – | – | – | – |

### 3.3 Mechanism 3: Reduced muscle command rate

Decreasing the maximum control rate (*β*) reduced peak velocity across all energetic models (Fig. 7A). At *β* = 1, all models produced a peak velocity of approximately 240 cm/s, with the exception of SMA, which reached *≈*220 cm/s. At *β* = 0.01, peak velocity converged to approximately 80–100 cm/s across all models.

Decreasing *β* also prolonged movement time across all energetic models (Fig. 7B). At *β* = 1, all models produced movement times of approximately 280 ms. At *β* = 0.01, most models reached approximately 550–600 ms, with the exception of MER-Uchida, which stabilized at approximately 480 ms. The spread between models was largest at *β* = 0.01 and collapsed at *β* = 1, where all models converged. The confidence intervals were also widest at *β* = 0.01, particularly for `SMA-Mass`, indicating greater variability at the lowest control rate.

### 3.4 Drinking task

The original model parameters (100 % muscle properties and *β* = 1.0), together with *λ* = 27, served as the baseline, producing peak velocities of 214 cm/s in Movement 1 and 291 cm/s in Movement 2 (Table 3). Starting from this baseline configuration, we combined reductions in muscle properties with reductions in control rate (*β*) while keeping the energy penalization fixed. Both mechanisms reduced peak velocity on their own, but their combination quickly compromised task performance: the more the muscle properties were reduced, the narrower the range of control rates that still allowed the hand to reach the target, until only *β* = 1.0 remained feasible at the 40 % level. This condition, in which only muscle properties were reduced, produced the slowest movement overall, lowering peak velocity to 101 cm/s in Movement 1 and 108 cm/s in Movement 2. Although scaling muscle properties to 80 % with *β* = 0.01 yielded a slightly lower peak velocity in Movement 1 (92 vs. 101 cm/s), it produced a considerably faster Movement 2 (155 vs. 108 cm/s), resulting in a higher peak velocity averaged across both movements.

**Table 3.** Peak velocities in the drinking task under combined reduction of muscle properties and control rate. Peak velocities for MER-Uchida when all muscle properties were scaled simultaneously (Level) and combined with different control rates (*β*), with the energy penalization fixed at *λ* = 27. The 100 % level with *β* = 1.0 corresponds to the baseline (original model parameters). Bold values indicate the lowest peak velocity within each column. For each movement, the highest and lowest peak velocities across all conditions are highlighted in **orange** and **blue**, respectively. Entries marked with – indicate conditions in which the hand did not reach the target.

|  | **Peak Velocity (cm/s)** |  |  |  |  |  |
|  | **Movement 1**, *t* ∈ [0, 1000] ms |  |  | **Movement 2**, *t* ∈ [1000, 2000] ms |  |  |
| **Level (%)** | *β* = 1.0 | *β* = 0.1 | *β* = 0.01 | *β* = 1.0 | *β* = 0.1 | *β* = 0.01 |
|---|---|---|---|---|---|---|
| 100 | **214** | 156 | 98 | **291** | 244 | 180 |
| 80 | 184 | 137 | **92** | 271 | 225 | **155** |
| 60 | 145 | **125** | – | 214 | **185** | – |
| 40 | **101** | – | – | **108** | – | – |
| 20 | – | – | – | – | – | – |

Reducing muscle properties slowed the movement and right-skewed the velocity profile (Fig 8). In the baseline condition, both movements were completed quickly with nearly symmetric velocity profiles: the hand reached the bottle and the mouth within *≈*300 ms of each movement onset and remained nearly stationary for the rest of each interval. In the slowest condition (40 % level), peak velocity occurred early in each movement and was followed by a prolonged deceleration phase, with the hand approaching each target gradually and reaching it only near the end of the available time.

## 4 Discussion

We investigated three mechanisms to reduce peak velocity and generate physiologically plausible movement kinematics. All three mechanisms successfully reduced peak velocities from an unrealistically high *≈*232 cm/s to values below *≈*100 cm/s for a 20 cm movement, consistent with the range reported for healthy young adults [11] and described in Section 2.5. Beyond matching peak velocity, all three mechanisms reproduced the characteristic asymmetric bell-shaped velocity profiles observed in human movements: as movement velocity decreased, profiles became progressively more right-skewed (Fig 12 and 14), in agreement with previously reported kinematic asymmetries [35, 36]. Having established that all three mechanisms produce physiologically plausible kinematics, we selected the parameter configurations that best reproduced slow movement dynamics and evaluated them on a more realistic and representative daily living task, a reach-to-drink movement (Fig 4). The proposed mechanisms successfully generated reaching movements with peak velocities within the physiological range, demonstrating their potential applicability to activities of daily living such as drinking.

Studies of older adults (60–70 years old) have reported peak velocities between 50 cm/s and 80 cm/s for movements of approximately 16 cm [37, 38], while Parkinsonian patients showed even lower peak velocities of around 40 cm/s for similar distances [39]. Our lowest simulated velocities, ranging from 62 to 80 cm/s for movements of 20 cm, partially overlap with the range observed in older adults, suggesting that the proposed mechanisms may capture aspects of the movement slowing associated with aging, though they do not yet reach the more severe slowing characteristic of Parkinson’s disease. However, achieving these low velocities required extreme and physiologically unrealistic parameter configurations, specifically reducing muscle properties to 20% of their original values (Table 1) or constraining the control rate to 1% of its original value (Fig 7), which limits the biological interpretability of these results.

### 4.1 Mechanism 1: Higher energetic cost

Across all energetic models, peak velocity responded non-monotonically over the moderate penalty range (*λ ∈ {*3, 9, 27*}*), while energy expenditure decreased monotonically with *λ* (Fig 5A-B). This dissociation suggests that the agent exploited the intrinsic motor redundancy of the musculoskeletal system to reduce energy expenditure by adjusting muscle activation patterns while preserving a comparable kinematic trajectory, regardless of the specific energetic formulation applied. This interpretation is supported by a reduction in the muscle co-contraction index with increasing *λ*, without a corresponding change in the kinematic strategy (Fig 10).

**Fig 10.**
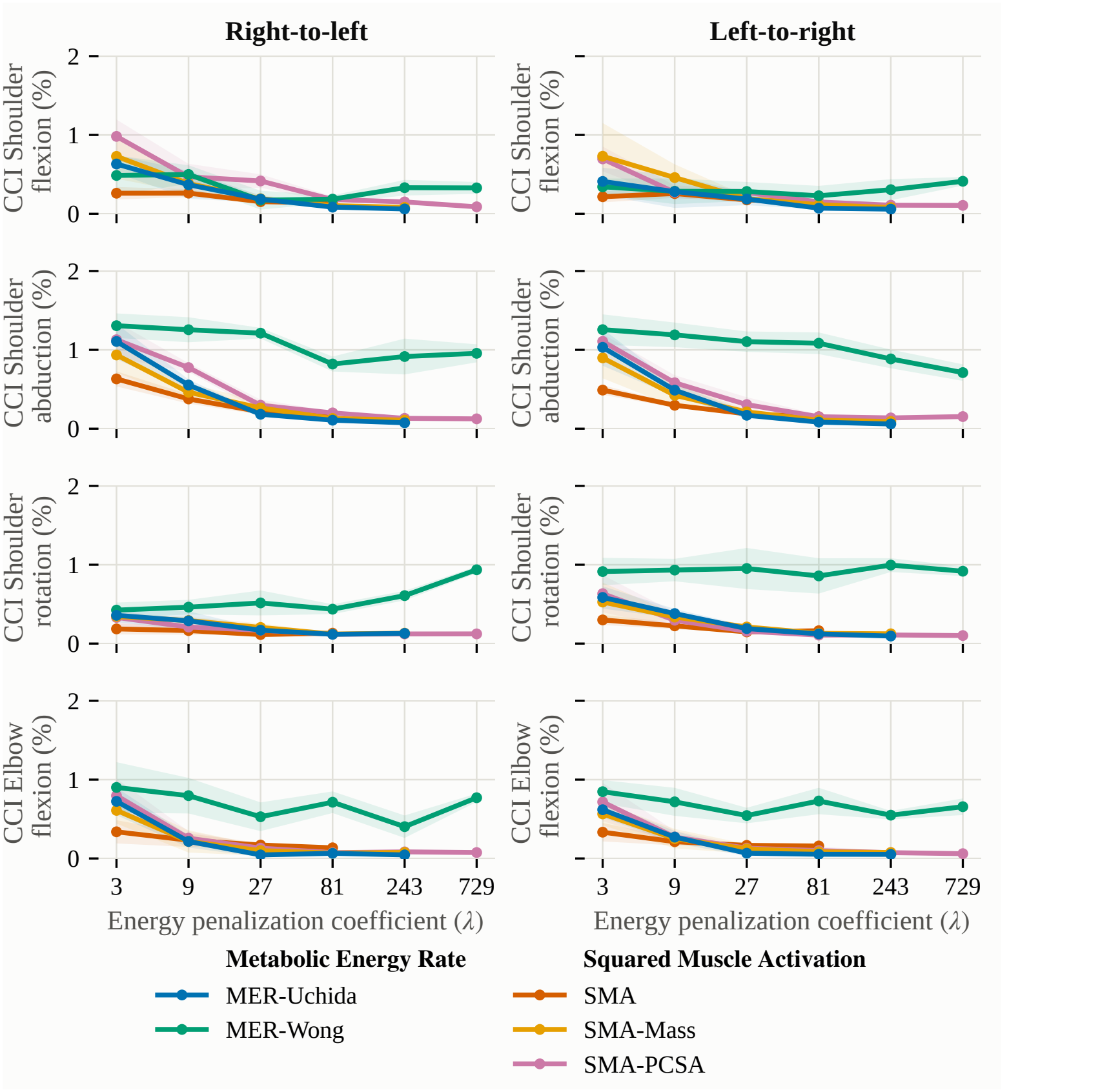
Co-contraction index (CCI) at the shoulder and elbow joints across different energy penalization levels (*λ*). A CCI of 2 indicates maximum co-contraction, while 0 indicates no co-contraction.

A complementary interpretation for the non-monotonic peak velocity response is that multiple kinematic solutions may be comparably optimal under the given reward function (Eq. 1): since the optimizer distinguishes solutions solely by their cumulative reward, velocity profiles that yield comparable returns are effectively interchangeable, and no consistent preference for any particular kinematic trajectory is expected. Our results are consistent with both interpretations, as total reward remained comparable within the moderate penalty range (*λ ∈ {*3, 9, 27*}*; Fig 6A), while the energetic cost (*≈* 0.3, *≈* 0.6, and *≈* 1.0 for *λ* = 3, 9, and 27, respectively; Fig 6C) remained small relative to the task reward (*≈* 2.3; Fig 6B).

Notably, while the similar task rewards across *λ ∈ {*3, 9, 27*}* imply that low-energy solutions were available to all agents in this range, those trained at *λ* = 3 consistently converged to more energetically costly strategies than those at *λ* = 27 (Fig 5A-B). One explanation lies in the optimization landscape: at *λ* = 3, the energetic cost contributes weakly to the total reward signal (Fig 6A), providing insufficient gradient pressure to escape local optima characterized by high but task-effective muscle activations. A complementary explanation is that the transition from excessive co-contraction to selective muscle recruitment represents a fundamental reorganization of the motor control strategy rather than a smooth, incremental adjustment, one that may require a stronger energetic incentive to be initiated. Together, these explanations suggest that the energy penalty must exceed a minimum threshold not only to reduce overall energy consumption, but to meaningfully reshape the coordination strategy on which the optimizer converges.

Among the five energetic models evaluated, MER-Uchida and `MER-Wong` produced the largest reductions in peak velocity. This outcome is likely a direct consequence of intrinsic properties of their energetic formulations, which implicitly promote movement smoothness through optimization criteria that extend beyond muscle activation alone. Specifically, MER-Uchida penalizes heat release, a quantity that depends on muscle fiber length, velocity, and activation level, thereby discouraging fast muscle fiber dynamics. `MER-Wong`, on the other hand, incorporates a force-rate cost term that penalizes rapid changes in muscle force, encouraging gradual and smooth force trajectories; although the original formulation derives this cost theoretically from muscle forces, its practical implementation relies on joint torques as an approximation. Both models also include mechanical work as a component of the metabolic energy cost, making them sensitive not only to the magnitude of muscle activation but also to the temporal dynamics of muscle force and fiber length. Together, these additional constraints likely guided the optimizer toward solutions with lower peak velocities and smoother force profiles compared to formulations that minimize muscle activation alone (e.g., SMA, `SMA-PCSA`, `SMA-Mass`).

`MER-Wong` showed an strong influence on movement kinematics; however, the trained control policy produced high muscle activation regardless of the penalization level (Fig 10). This may be explained by the energetic formulation, which considers only joint states to estimate metabolic energy, resulting in low mechanical work at the joints and a low torque rate-of-change but high muscle activation patterns.

### 4.2 Mechanism 2: Age-related modifications of muscle mechanical properties

Extending the work of [15], we applied age-related modifications to four muscle mechanical properties (*f*_max_, *v*_max_, *c*_act_, and *c*_deact_) in a more representative musculoskeletal arm model comprising 40 muscle actuators and 13 degrees of freedom. When applied in isolation, all four parameters produced comparable reductions in peak movement velocity. This finding contrasts with that of [15], who reported that modifying *c*_deact_ alone had no effect on movement kinematics. In Appendix B.3, we show that this discrepancy arises because, in the absence of energy penalization, the effect of *c*_deact_ is obscured by compensatory muscle activation.

To construct a clinically informed aging scenario, we drew parameter values from the literature on elbow muscle properties in older adults. Elbow muscles in older adults exhibit approximately 70 % of young adult maximum isometric force (*f*_max_) and maximum contraction velocity (*v*_max_) [32], and approximately 80 % of young adult muscle deactivation rate (*c*_deact_) [33]. No reference value for the muscle activation rate (*c*_act_) specific to elbow muscles has been directly reported; however, a reduction to approximately 70 % of young adult values can be inferred from the *≈*30 % increase in time to peak force observed in lower limb muscles [16, 17], which we adopted as a conservative approximation.

Applying these four age-scaled parameters simultaneously yielded a peak movement velocity of *≈*170 cm/s. This value remains substantially higher than the *≈*60 cm/s empirically reported in older adults [40], suggesting that age-related changes in muscle mechanical properties alone are far from sufficient to explain the movement slowness observed in older adults. Increasing the energy penalization term to *λ* = 243 reduced peak velocity to *≈*83 cm/s, still above the empirically observed range, and at the cost of endpoint accuracy: the position threshold required to define movement termination increased from 3 cm to 5 cm. Although a decline in endpoint accuracy is consistent with aging, the magnitude of degradation observed here exceeds what is typically reported in clinical studies [41].

### 4.3 Mechanism 3: Reduced muscle command rate

Decreasing the scaling parameter *β* directly limited how fast muscle commands can change and made movements slower and longer, with both peak velocity and movement duration changing linearly with log(*β*) (Fig 7A–B). This slowing arises because muscle commands drive muscle activation through first-order dynamics (Eq. 5), and muscle force scales with activation (Eq. 6), so constraining how fast the commands can change limits how fast muscle force can develop. Consistent with this, the maximal rate of force development in humans is set by how fast motor neurons are recruited and increase their discharge rate [42], and parkinsonian patients show a reduced rate of force development during isometric contractions [23, 43]. However, to the best of our knowledge, neither the rate of change of muscle commands nor the rate of force development has been quantified during reaching movements in Parkinson’s disease.

Our results can therefore only be compared qualitatively with clinical observations, and it remains unknown whether the simulated reductions in control rate fall within the range observed in patients.

## 5 Conclusion

In this study, we used reinforcement learning to control a musculoskeletal arm model with 40 muscles and 13 degrees of freedom, and we tested three candidate mechanisms of movement slowing: increasing the energetic cost (Mechanism 1), emulating age-related changes in muscle properties (Mechanism 2), and constraining the rate of change of muscle commands (Mechanism 3). All three mechanisms reduced peak hand velocity from an unrealistically fast baseline of *≈*232 cm/s to below the *≈*100 cm/s observed in healthy young adults, and at their strongest settings to values within the range reported for healthy older adults. The mechanisms differed mainly in what each required to achieve this slowing. Mechanism 2 reached the lowest velocities (*≈*62 cm/s), but only when all muscle properties were simultaneously reduced to 20 % of their original values. Mechanism 3 produced peak velocities of *≈*80–100 cm/s, but only when the control rate was constrained to 1 % of its original value. The effects of both mechanisms were consistent across the five energetic formulations we considered, indicating that they are robust to the choice of metabolic energy model. Mechanism 1, in contrast, depended strongly on that choice: only `MER-Wong` reduced peak velocity below the young-adult reference (*≈*66 cm/s at *λ* = 729), whereas MER-Uchida reached *≈*140 cm/s and the `SMA` models *≈*180 cm/s before training failed at higher penalization levels. Finally, with all three mechanisms, the policy reproduced the transition observed in human reaching from symmetric bell-shaped velocity profiles in fast movements to asymmetric, right-skewed profiles in slow movements.

These slowing effects also held in a larger workspace and in a multi-target task inspired by drinking, a common activity of daily living (ADL): reducing muscle properties to 40 % of their original values lowered peak velocity from *≈*214–291 cm/s to *≈*100–110 cm/s, showing that the mechanisms extend beyond simple point-to-point reaching. However, when parameters were restricted to physiologically plausible ranges, the resulting peak velocities remained above those reported for older adults and individuals with neurodegenerative motor disorders; for example, muscle properties scaled to values reported for older adults still produced peak velocities of *≈*170 cm/s.

This discrepancy, together with the unrealistically fast baseline, suggests that a reward function based only on task and energetic terms does not capture all the factors that the central nervous system considers when planning reaching movements. By disentangling the energetic, muscular, and neural contributions to slow reaching, this work clarifies how each factor shapes movement speed and provides a principled basis for generating slow-movement references for assistive and rehabilitation applications.

## A Mechanism 1: Higher Energetic Cost

### A.1 Normalization of metabolic energy rates

To determine the normalization values for the MER-Uchida and `MER-Wong` energy rate formulations, we recorded 100 reaching movements using a control policy trained under the `SMA` model, following the evaluation setup described in Section 2.5. At each time step, MER-Uchida predicts a vector of energy rates at the muscle level while `MER-Wong` predicts energy rates at the joint level; in both cases we took the maximum value across all elements. The maximum energy rate predicted by MER-Uchida reached *∼*170 W at the lowest energy penalization (*λ* = 3), while `MER-Wong` reached *∼*200 W at *λ* = 9 (Fig. 9). These empirically derived maximum values were used to normalize the energy rate predictions of MER-Uchida and `MER-Wong` before using them to compute the reward value (Eq. 1). Normalized values were subsequently clipped to a maximum of 2 to prevent large outliers from destabilizing the learning process.

### A.2 Muscle co-contraction index per joint movement

Muscles were grouped into agonist and antagonist for each joint movement based on their mean activation level, where the agonist was defined as the group with the higher mean activation and the antagonist as the group with the lower. Following [44], the co-contraction index was computed as

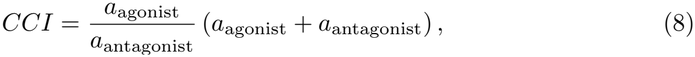

where *a*_agonist_ and *a*_antagonist_ denote the mean muscle activation of the agonist and antagonist groups, respectively. The CCI produces values in the range [0, 2]. Although the model comprises 7 joints, the analysis was restricted to the shoulder and elbow joints. Across all joints and energetic models, the CCI decreased monotonically with increasing energy penalization, with the exception of `MER-Wong` (Fig 10).

### A.3 Effect of penalty coefficient for right-to-left movements

**Fig 11.**
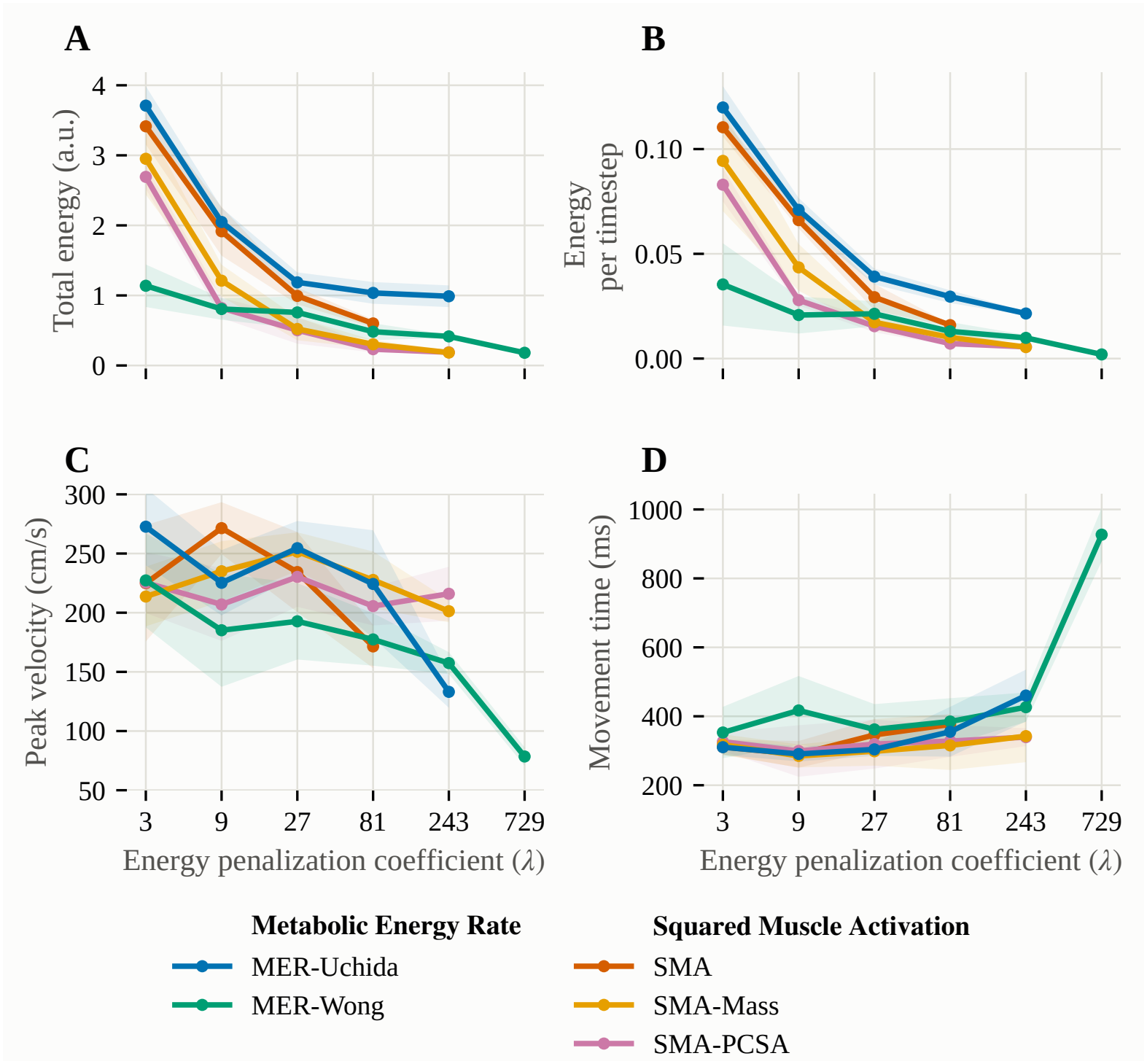
Effect of the energy penalization coefficient *λ* on (**A**) total energy, (**B**) energy per timestep, (**C**) peak velocity, and (**D**) movement time for right-to-left movement direction. Lines represent the mean across five independently trained agents, shaded bands indicate *±*1 standard deviation. `SMA-Mass`, `SMA-PCSA` and MER-Uchida converged only for *λ ≤* 243 and `SMA` only for *λ ≤* 81, as training failed at higher *λ* for these models.

### A.4 Effect of penalty coefficient on kinematics profiles

**Fig 12.**
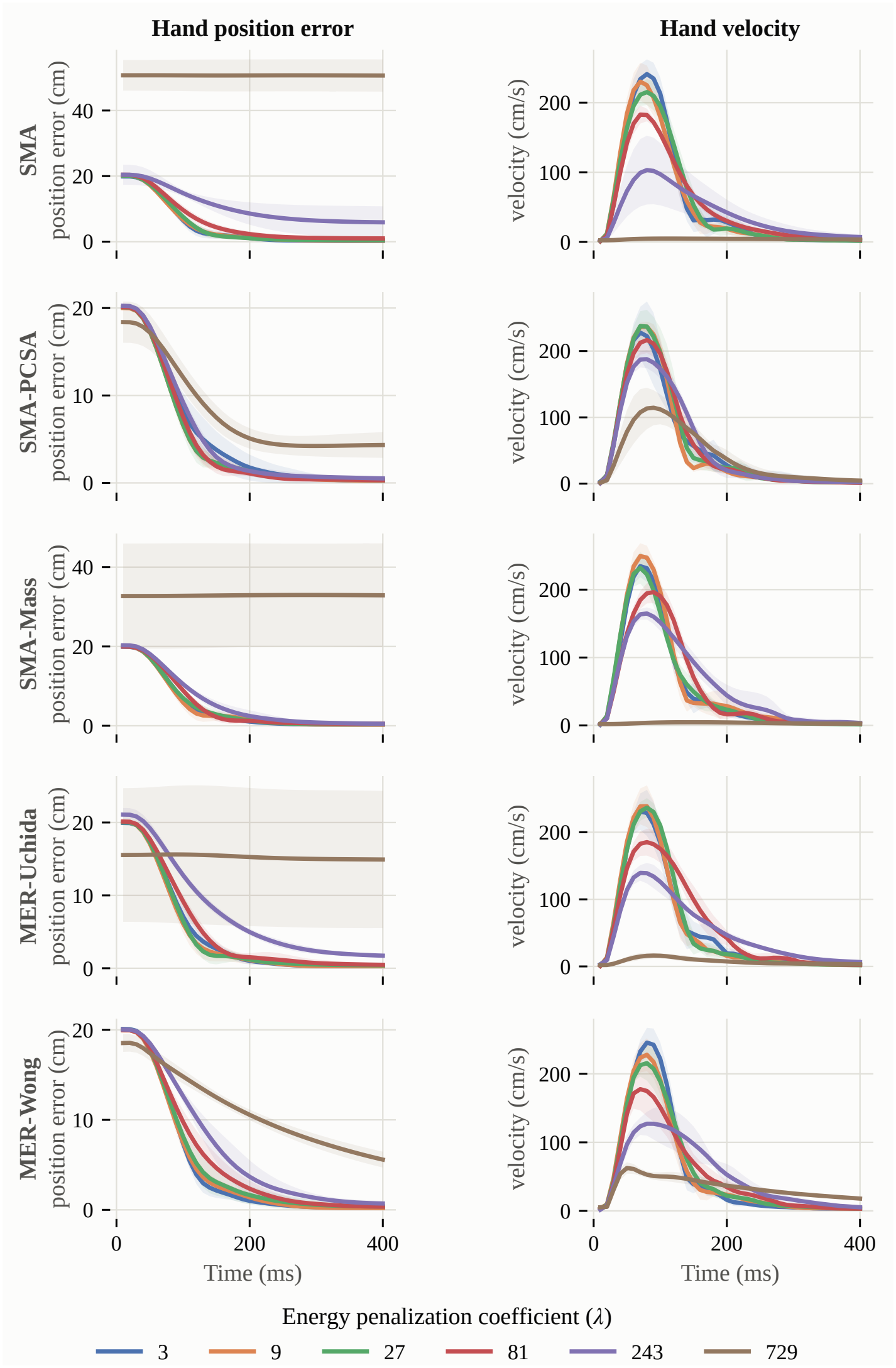
Effect of the energy penalization coefficient *λ* on hand position error and hand velocity for each energetic model (rows), during left-to-right reaching movements. Lines represent mean across five independently trained agents; shaded bands indicate *±*1 s.d. Movement kinematics were recorded over 400 ms window.

## B Mechanism 2: Age-related modifications of muscle contractile and activation properties

### B.1 Effect reduced muscle properties on all energetic models

**Table 4.** Peak velocity and movement time for all energetic models (left-to-right direction, *λ* = 27) under simultaneous reduction of all muscle mechanical properties. The 100% level corresponds to the original model parameters. Entries marked with – indicate optimization failures. For each parameter level, the largest **decrease** and **increase** relative to each reduction level are highlighted in **blue** and **orange**.

|  | **Peak Velocity (cm/s)** |  |  |  |  | **Movement Time (ms)** |  |  |  |  |
| **Level**<br>(%) | MER-Uchida | MER-Wong | SMA | SMA-PCSA | SMA-Mass | MER-Uchida | MER-Wong | SMA | SMA-PCSA | SMA-Mass |
|---|---|---|---|---|---|---|---|---|---|---|
| 100 | 232 | 252 | 252 | **215** | 225 | 266 | **329** | 327 | 323 | 291 |
| 80 | **170** | 216 | 214 | 192 | 198 | 330 | 342 | 368 | **384** | 372 |
| 60 | 153 | **140** | 141 | 143 | 173 | 332 | 409 | 427 | **472** | 435 |
| 40 | 120 | **94** | 96 | 109 | 112 | 434 | 615 | **654** | 581 | 564 |
| 20 | 62 | 48 | 47 | 48 | **45** | 696 | 889 | 879 | 916 | **929** |
| 5 | – | – | – | – | – | – | – | – | – | – |

**Table 5.**
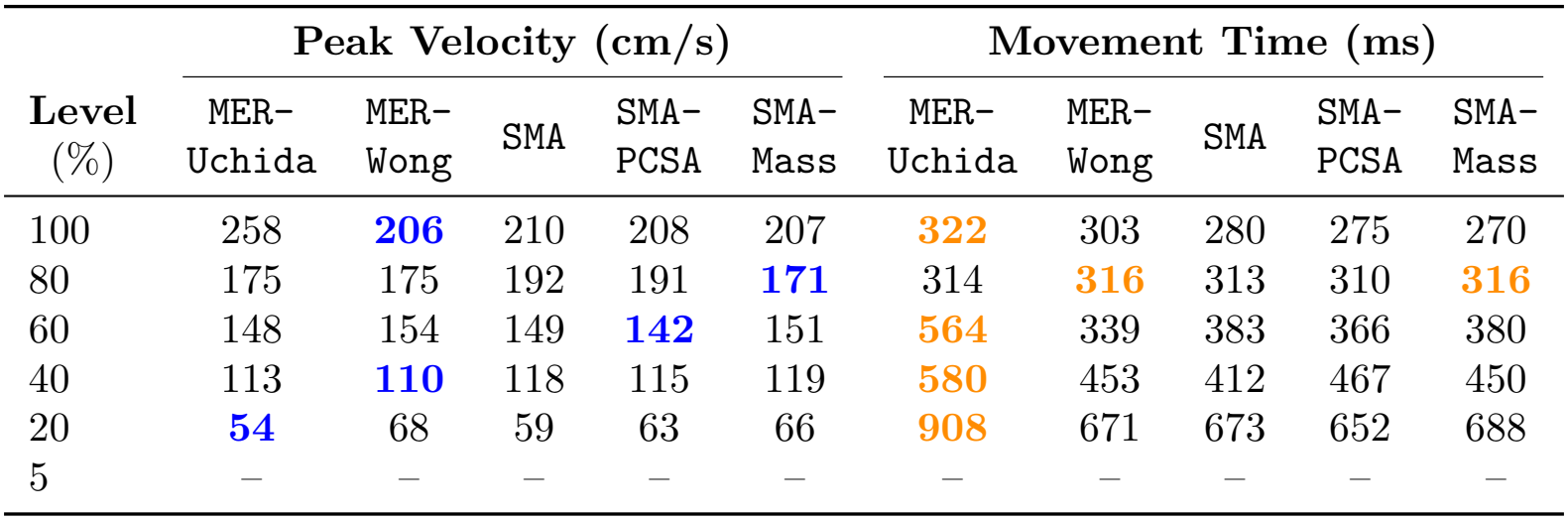
Peak velocity and movement time for all energetic models (right-to-left direction, *λ* = 27) under simultaneous reduction of all muscle mechanical properties. The 100% level corresponds to the original model parameters. Entries marked with – indicate optimization failures. For each parameter level, the largest **decrease** and **increase** relative to each reduction level are highlighted in **blue** and **orange**.

### B.2 Effect reduced muscle properties on kinematics profiles

**Fig 13.**
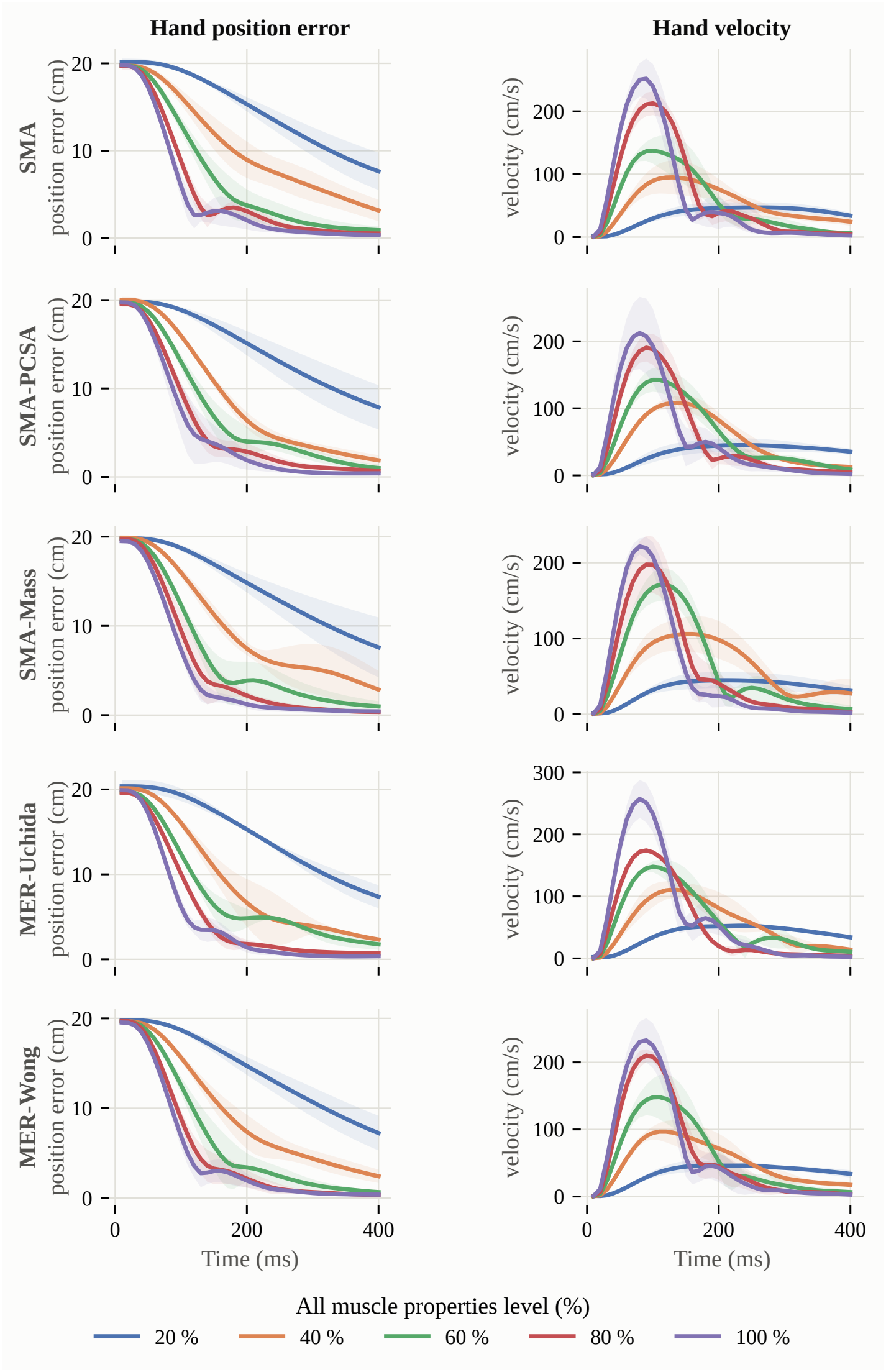
Effect of simultaneous reduction of all muscle properties on hand position error and hand velocity for each energetic model (rows), during left-to-right reaching movements. Lines represent mean across five independently trained agents; shaded bands indicate *±*1 s.d. Movement kinematics were recorded over 400 ms window.

### B.3 Effect of lower muscle deactivation rate on simplified arm model

To investigate this discrepancy, we reduced the complexity of our arm model to two antagonistic muscles (triceps brachii long head and biceps brachii long head) acting about a single joint (elbow), a comparable configuration to that of [15]. Unlike [15], each muscle preserved its original mechanical parameters rather than sharing identical values. We then repeated the deactivation rate reduction experiment. Even in this simplified configuration, reducing the muscle deactivation rate constant produced lower peak velocities, indicating that this effect is independent of model complexity (Table 6). It should also be noted that [15] evaluated muscle property effects on motor performance rather than movement slowness specifically; nevertheless, our control policy still yielded higher mean squared errors as the *c*_deact_ was reduced (Table 6).

**Table 6.** Peak velocity and mean squared error for MER-Uchida (simplified arm model) under reduction of muscle deactivation rate *c*_deact_ at different energy penalization levels (*λ*). The 100% level corresponds to the original model parameters. Entries marked with – indicate optimization failures.

|  | **Peak Velocity (cm/s)** |  | **Mean squared error (deg)** |  |
| **Level (%)** | *λ* = 0 | *λ* = 27 | *λ* = 0 | *λ* = 27 |
|---|---|---|---|---|
| 100 | 520 | 519 | 4.74 | 4.18 |
| 80 | 513 | 508 | 4.66 | 4.68 |
| 60 | 477 | 487 | 4.79 | 5.37 |
| 40 | 428 | 462 | 4.65 | 4.93 |
| 20 | 350 | 383 | 4.92 | 5.09 |
| 5 | 274 | 274 | 3.86 | 3.56 |

One important remaining difference between the two implementations is the control policy: [15] optimized for task reward alone, which tends to produce high muscle activation patterns, whereas our formulation includes an additional energy penalization term that drives the policy toward moderate-to-low activations and reduced co-contraction. To evaluate this difference, we disabled the energy penalization term (*λ* = 0) and repeated the *c*_deact_ reduction experiment; the resulting control policy predicted comparable mean squared errors across *c*_deact_ conditions (Table 6), consistent with the result reported by [15]. We therefore hypothesize that, under high-activation control policies, the effect of reduced *c*_deact_ on endpoint accuracy is obscured by compensatory antagonist activation. Notably, peak velocity remained sensitive to reductions in *c*_deact_ regardless of the energy penalization term, suggesting that deactivation dynamics influence movement speed through a mechanism that cannot be fully compensated by co-contraction.

## C Mechanism 3: Constrained maximum control rate

### C.1 Effect of maximum command rate on kinematics profiles

**Fig 14.**
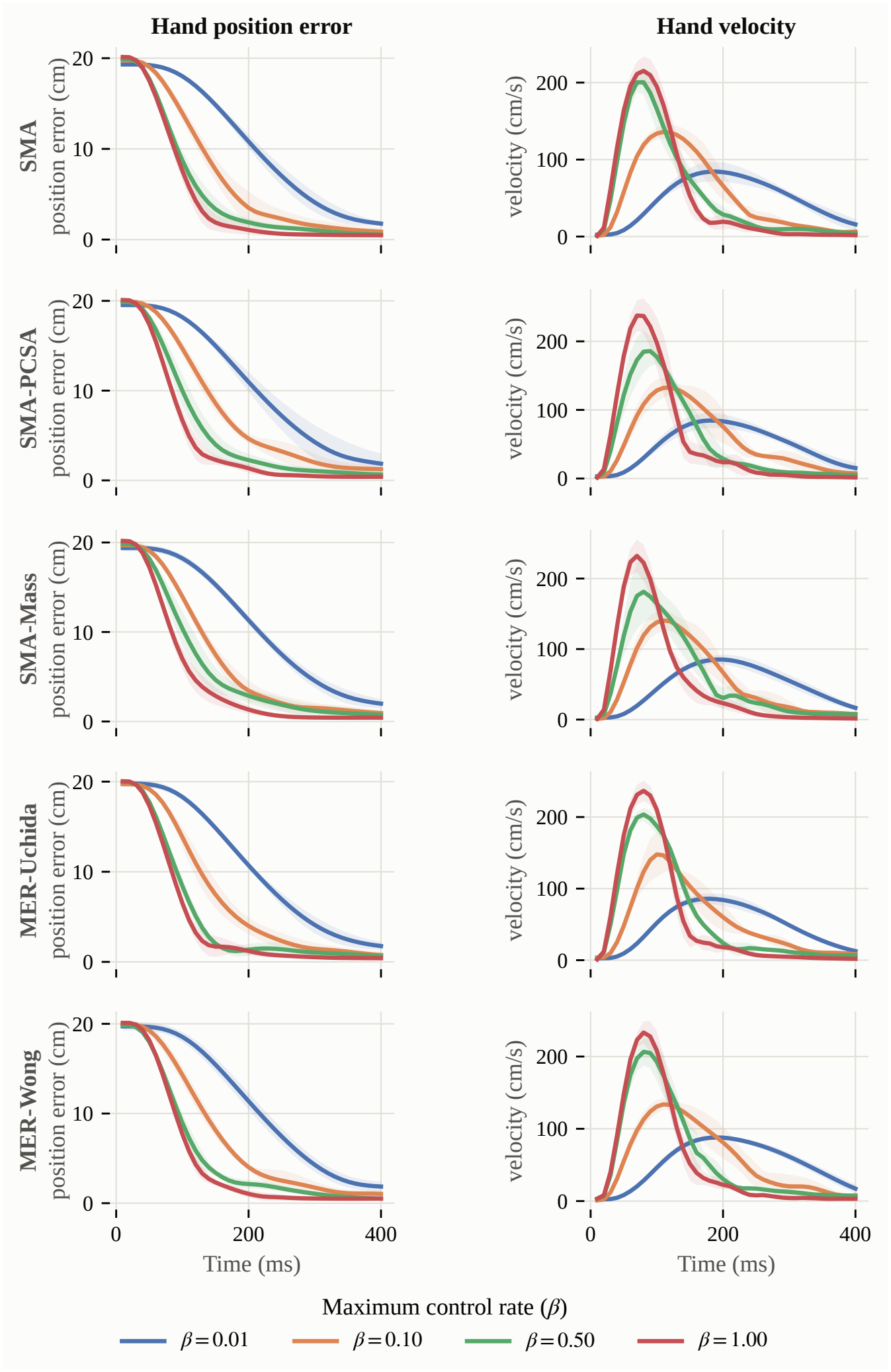
Effect of the maximum control rate *β* on hand position error and hand velocity for each energetic model (rows), during left-to-right reaching movements. Lines represent the mean across five independently trained agents; shaded bands indicate *±*1 s.d. Movement kinematics were recorded over a 400 ms window.

### C.2 Effect of maximum command rate for right-to-left movements

**Fig 15.**
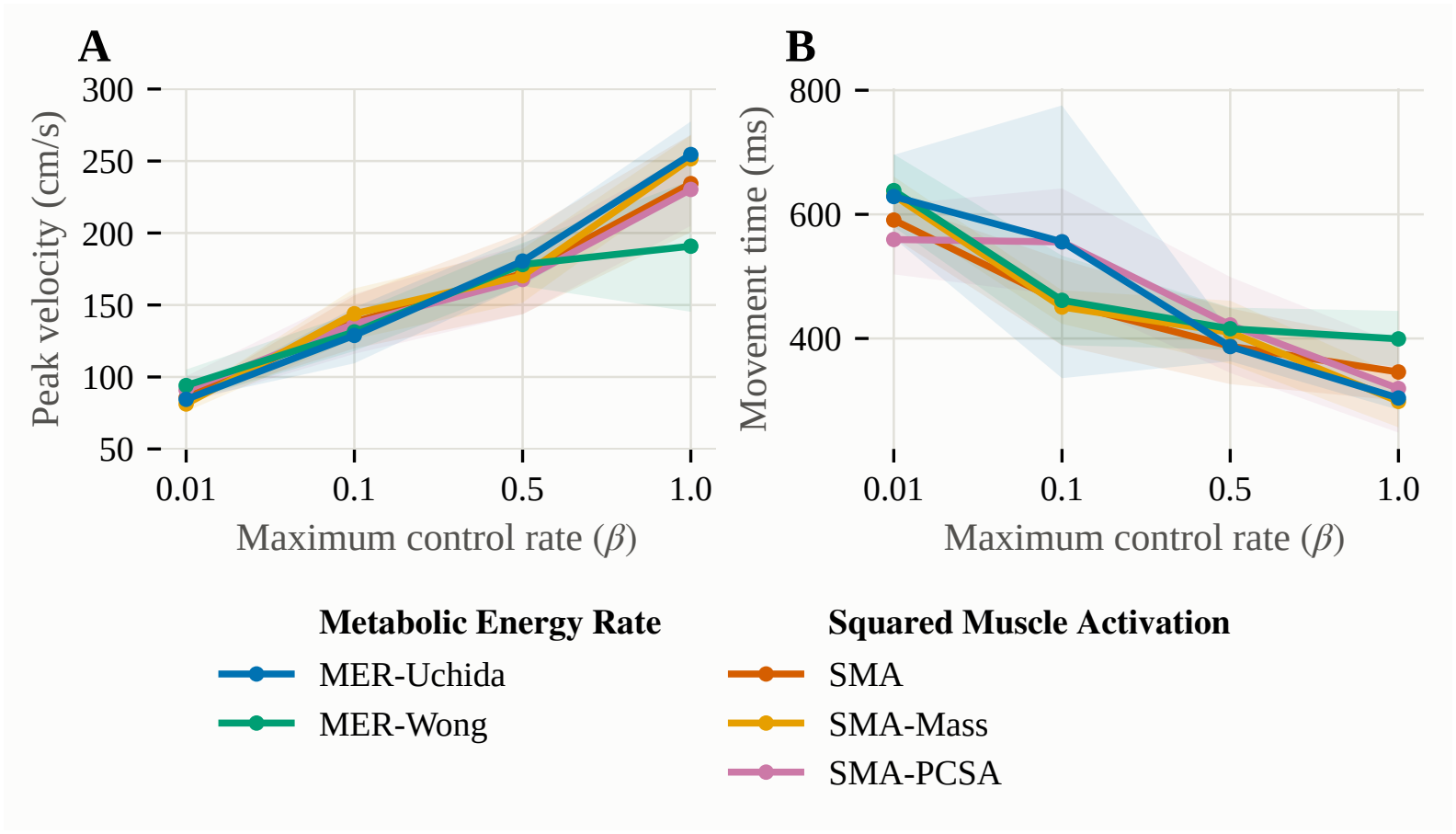
Effect of the maximum control rate (*β*) on (**A**) peak velocity and (**B**) movement time for five energetic models and right-to-left movement direction. Lines represent the mean across five independently trained agents, shaded bands indicate *±*1 standard deviation.

## D Drinking task

The fastest movement was produced by the original model parameters (100 % muscle level) combined with the maximum control rate (*β* = 1), whereas the slowest successful movement was obtained when all muscle properties were simultaneously reduced to 40 % of their original values, also with *β* = 1 (Fig 16). Although some parameter combinations yielded even lower peak velocities, these policies failed to reach the targets and therefore did not satisfy the position success criterion (Fig 17). Combining a moderate reduction of muscle properties (80 %) with the lowest control rate (*β* = 0.01) produced peak velocities comparable to the 40 % condition during the first sub-movement (reaching to the bottle), but considerably higher peak velocities during the second sub-movement (bottle to the mouth).

**Fig 16.**
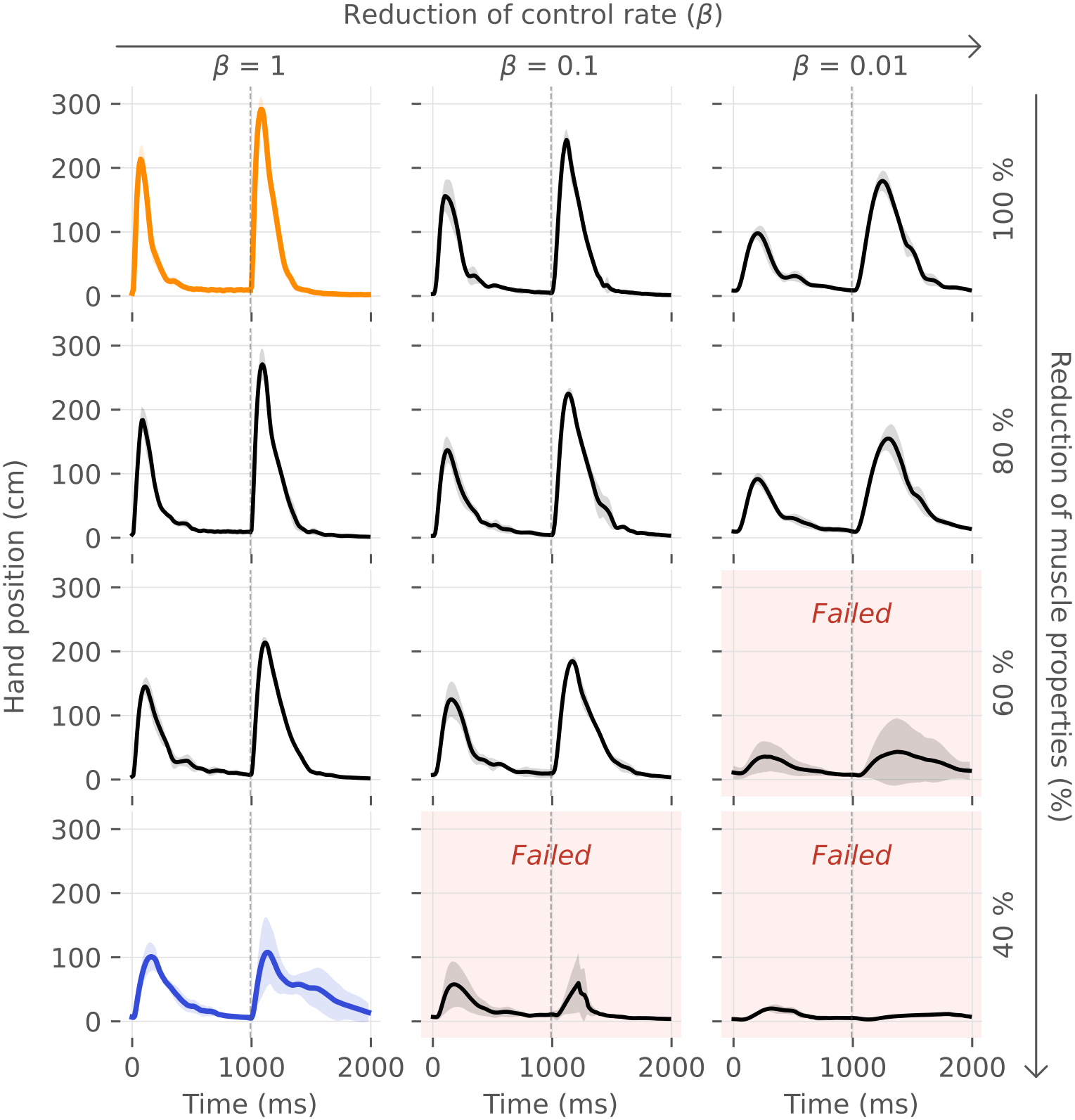
Drinking-task velocity profiles under combined reductions of muscle properties and control rate. Rows: muscle property level (% of original values); columns: maximum control rate *β*. Solid lines show the mean and shaded areas *±*1 SD; the dashed line marks the onset of the second sub-movement. Red panels failed the kinematic success criterion. The fastest (100 %, *β* = 1) and slowest successful (40 %, *β* = 1) movements are shown in **orange** and **blue**, respectively.

**Fig 17.**
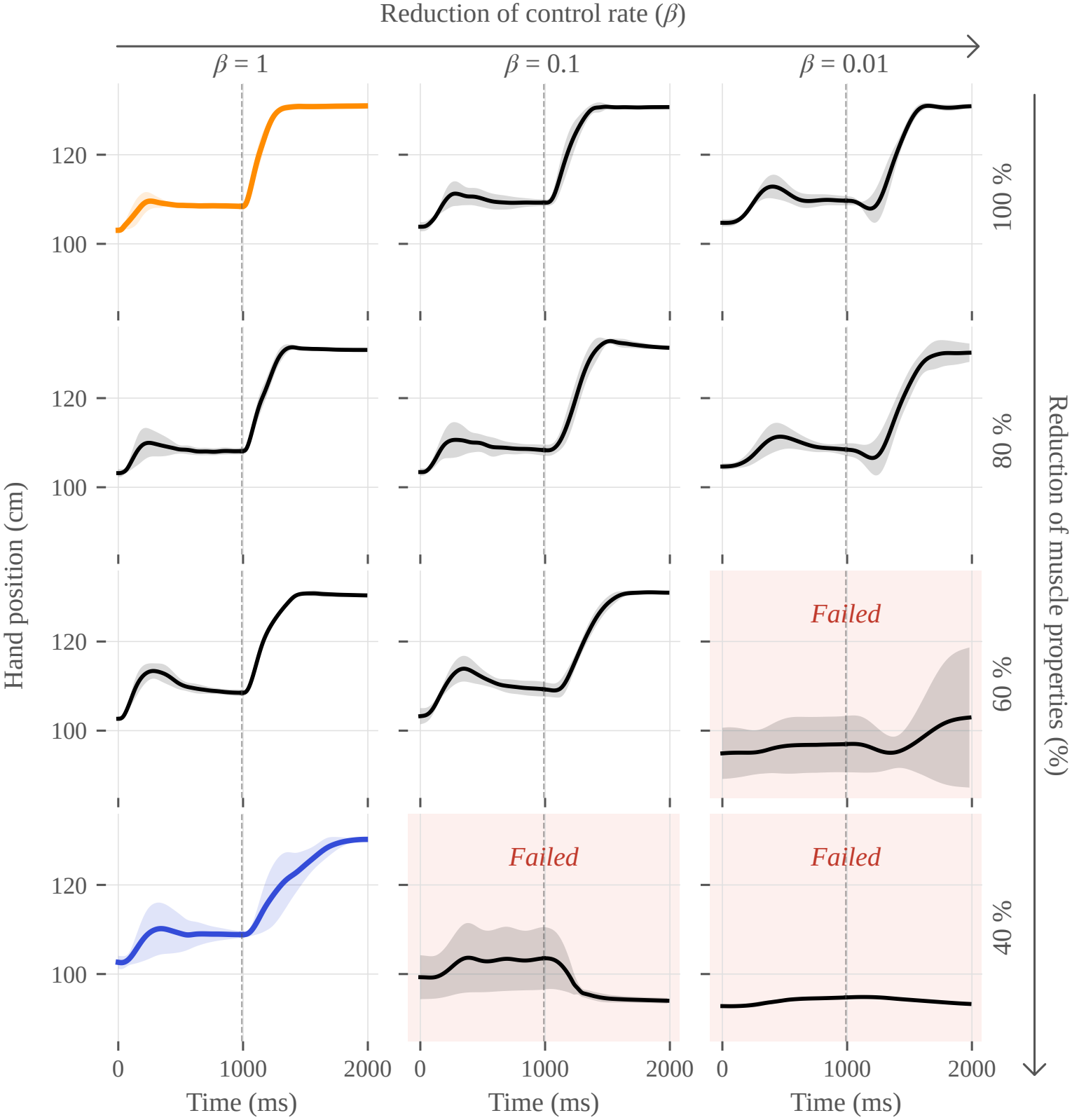
Drinking-task position profiles under combined reductions of muscle properties and control rate. Rows: muscle property level (% of original values); columns: maximum control rate *β*. Solid lines show the mean and shaded areas *±*1 SD; the dashed line marks the onset of the second sub-movement. Red panels failed the kinematic success criterion. The fastest (100 %, *β* = 1) and slowest successful (40 %, *β* = 1) movements are shown in **orange** and **blue**, respectively.

## Footnotes

1 The code used to optimize the control policies and simulate the musculoskeletal model will be available on https://github.com/JhonPool4/slower-reaching-arm-movements

